# *TP53* Mutation Class Predicts AKT Inhibitor Response in *PTEN*-Altered Prostate Cancer

**DOI:** 10.64898/2026.12.11.773422

**Authors:** Lore Hoes, Rachel Nakagawa, Woogwang Sim, Samuel B. Hoelscher, Valbona Luga, Junghwa Cha, Julia C. McBride, Katelyn Herm, David Quigley, Rahul R. Aggarwal, Kalpit Shah, Rohit Bose

## Abstract

AKT inhibitors were approved for PTEN-deficient prostate cancer in June 2026 despite no significant overall survival benefit in the pivotal trial, highlighting the need to identify responders. We developed a strategy for evolution-informed therapy interrogation, harnessing heterogeneous tumor evolution to overcome the scarcity of relevant models. Across 18 novel and heterogeneous androgen receptor-positive *Pten*-deleted lines, we identified increased AKT signaling and inhibitor sensitivity in lines harboring stabilized missense-mutant p53 proteins. Wild-type and *Trp53*-null states were resistant. This distinction extended to patients in the phase III AKT inhibitor ipatasertib trial: *TP53* missense tumors similarly exhibited increased AKT signaling and those patients derived significantly greater benefit from ipatasertib, with median radiographic progression-free survival increasing from 12.7 to 19.2 months, whereas patients harboring *TP53* truncation/deletion derived no meaningful benefit. Thus, *TP53* mutation class predicts AKT inhibitor response and may refine patient selection for newly approved AKT-directed therapy.

## Introduction

*PTEN* alterations are among the most common genomic events in aggressive prostate cancer and are strongly associated with metastasis, androgen receptor pathway inhibitor resistance, and poor clinical outcome^1–5^. These observations have led to extensive efforts to therapeutically target PI3K–AKT signaling, which is activated in *PTEN*-altered prostate cancer^6–14^. This culminated in the June 2026 approval of capivasertib, an AKT inhibitor (AKTi) in combination with an androgen receptor pathway inhibitor (ARPI) for PTEN-deficient androgen pathway modulation-sensitive (APMS) prostate cancer^15–19^. Notably, the pivotal phase III trial leading to this approval did not demonstrate an overall survival benefit^20^, highlighting the need to better identify patients who actually benefit from AKT inhibition. The variability in clinical response suggests that *PTEN* status alone incompletely captures the signaling states governing AKTi sensitivity in prostate cancer, consistent with recent observations that PTEN protein levels do not correlate with phospho-AKT protein levels^21^. Intriguingly, *TP53* alterations are among the most frequent co-occurring genomic events in *PTEN*-altered prostate cancer^22,23^, yet the biological and therapeutic consequences of this co-evolution remain incompletely understood beyond disruption of two canonical tumor suppressor pathways.

Understanding how the evolutionary biology of *PTEN*-altered prostate cancer shapes AKTi response remains challenging due to the lack of systems that preserve evolutionary tumor heterogeneity. LNCaP is the sole androgen receptor–positive (AR+) *PTEN*-altered prostate cancer cell line within the Cancer Cell Line Encyclopedia (CCLE), and it lacks the *TP53* co-evolved alterations frequently observed in *PTEN*-altered patient tumors^24–27^. More broadly, conventional prostate cancer systems are dominated by genomically static models that incompletely capture the mutational configurations and evolutionary selection processes observed in human disease. This highlights a critical gap between the evolutionary complexity of *PTEN*-altered prostate cancer and our ability to capture the variable clinical responses to AKTi.

To address this challenge, we developed a strategy for evolution-informed therapy interrogation by harnessing heterogeneous tumor evolution to overcome the scarcity of models. Using this strategy, we established 18 novel and heterogeneous Stochastically Emergent cell lines (SELs) derived from *Pten*-deleted prostate tumors. Unlike conventional engineered systems, SELs preserve the mutational and phenotypic heterogeneity that emerges during in vivo tumor evolution while remaining experimentally tractable for systematic therapy interrogation. AKTi sensitivity was not conferred uniformly by *Pten* deletion alone but instead emerged in SELs harboring stabilized missense-mutant p53 proteins at baseline. This distinction mirrored molecular and clinical observations in human prostate cancer: patients with *TP53* missense tumors exhibited increased AKT signaling and derived significantly greater benefit from AKT inhibition in the IPATential150 phase III trial, with median radiographic progression-free survival increasing from 12.7 to 19.2 months. By contrast, patients harboring *TP53* truncation/deletion derived no meaningful benefit. Together, our findings suggest that *TP53* mutation class predicts AKTi response in *PTEN*-altered prostate cancer and demonstrate that preserving tumor evolutionary heterogeneity can reveal clinically actionable signaling dependencies. Our results provide a rationale for evaluating AKT-directed therapies in prostate cancer patients whose tumors harbor co-occurring *PTEN*-alterations and *TP53* missense mutations.

## Results

### PTEN-altered prostate cancer exhibits distinct co-evolution with TP53 alterations

*PTEN* genomic alterations are among the most frequent and clinically consequential events in prostate cancer. In a large cross-sectional cohort with 3,211 prostate cancer cases (MSK-CHORD^28^), *PTEN*-altered tumors comprised 17% of cases, including 13% of primary tumors and 26% of metastatic tumors. *PTEN* alterations were associated with significantly shorter overall survival compared to *PTEN*-intact tumors (Figure 1A). This association persisted regardless of prior exposure to androgen deprivation therapy (ADT) or androgen receptor pathway inhibitors and was observed even in treatment-naïve metastatic biopsies (Figure S1A). Moreover, *PTEN* alterations were significantly enriched in tumors of patients previously treated with ADT or taxane chemotherapy (Figure S1B), and have also been shown to associate with metastasis, ADT resistance, and an aggressive variant clinical phenotype^29^. Collectively, these findings support a central role for *PTEN* alteration in aggressive prostate cancer progression and mortality.

**Figure 1:**
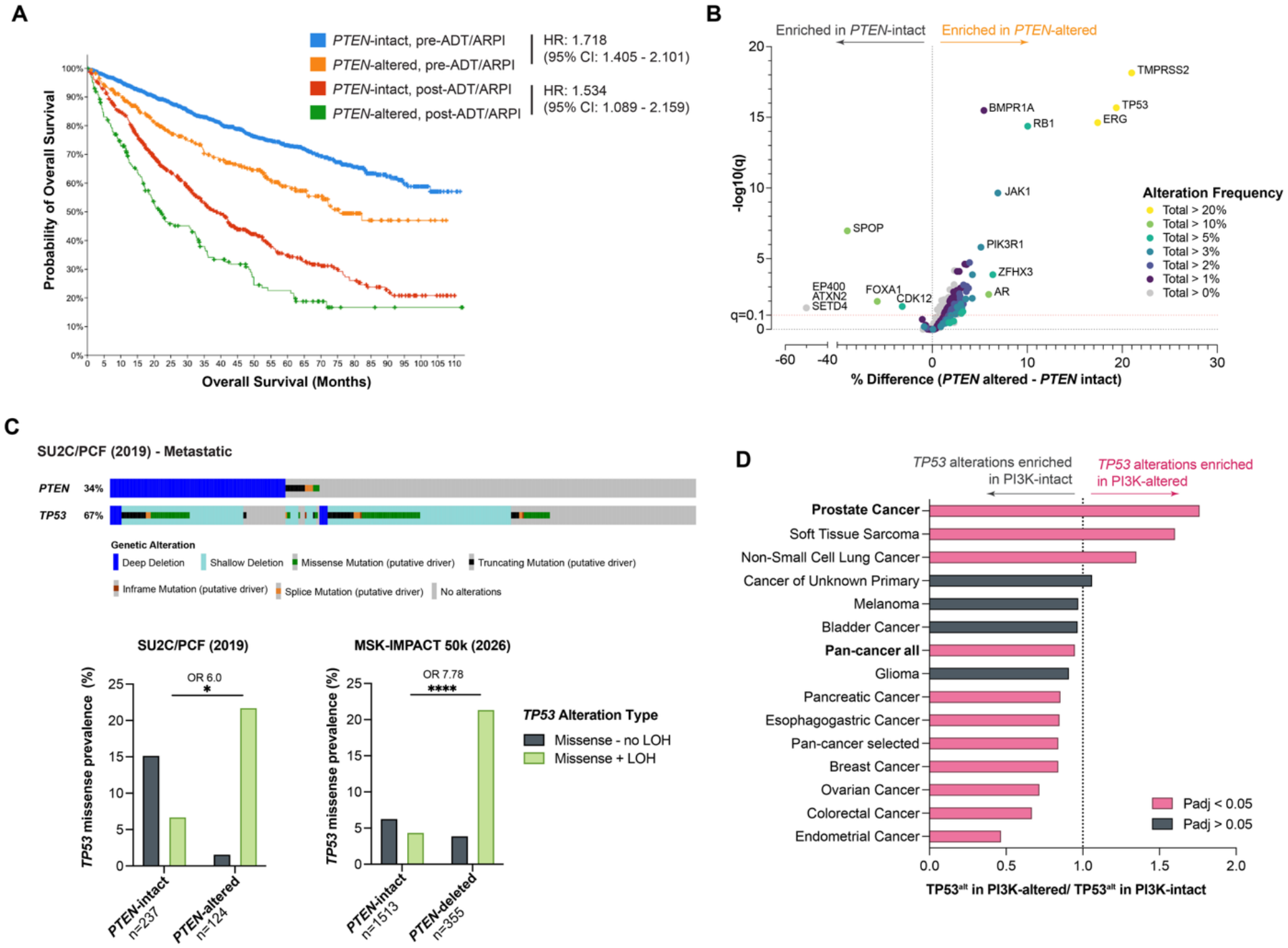
Clinical and genomic features of *PTEN*-altered prostate cancer reveal a distinct evolutionary pattern. **A.** Kaplan-Meier overall survival of prostate cancer patients (MSK-CHORD^28^) stratified by *PTEN* alteration status and exposure to AR-targeting therapies (ADT and/or ARPIs). Hazard ratios were determined using the univariate Cox proportional hazards model. **B.** Comparison of alteration frequencies of genes enriched in *PTEN*-altered prostate cancer (MSK-CHORD, N = 560) relative to *PTEN*-intact (MSK-CHORD, N = 2,651) or vice-versa. The percent difference in alteration frequency was quantified, and significance was assessed by a two-sided Fisher’s exact test with Benjamini-Hochberg correction. Dot color represents the absolute frequency at which each gene is altered in the total cohort. **C.** Prevalence of *TP53* missense mutations in prostate cancer patients (SU2C^34^, N = 361) and MSK-IMPACT 50k^35^ (N = 1,868) stratified by *PTEN* alteration. Oncoprint of the SU2C dataset is shown. Loss-of-heterozygosity (LOH) was inferred from shallow deletions concomitant with TP53 missense or truncating mutation (putative driver). Patient samples with *PTEN* and/or *TP53* gain or amplification were excluded from the analysis. Statistical tests to assess whether missense + LOH of *TP53* occur more often in *PTEN*-altered cases were performed using Fisher’s exact test for contingency tables. **D.** Co-occurrence of *TP53* alterations (TP53^alt^) with genomic alterations in the PI3K pathway in MSK-IMPACT 50k cross-sectional cohort. Cancer types with at least 1,500 profiled cases are shown. PI3K-altered tumors were defined by driver alterations in *PTEN*, *PIK3CA*, *PIK3R1*, and/or *AKT1*. The ratio represents the frequency of *TP53* Alteration in PI3K-altered versus PI3K-intact cases. Fisher’s exact test with the Benjamini–Hochberg correction for multiple hypothesis testing was used to assess enrichment significance.

*PTEN* alteration is canonically linked to PI3K-AKT pathway activation. However, the recent pivotal phase III trial that led to AKTi approval in APMS prostate cancer did not reveal a significant overall survival benefit in patients selected for PTEN-deficiency by immunohistochemistry^20^, despite sporadic durable responses observed in this and alternate AKTi trials^18^. These findings suggest that selection biomarkers beyond *PTEN* status itself may determine therapeutic response to AKTi. This possibility is particularly relevant given evidence that *PTEN-*altered prostate tumors evolve along trajectories distinct from *PTEN*-intact tumors. *PTEN*-intact tumors were significantly enriched for co-alterations in *SPOP*, *FOXA1*, and *CDK12* (Figure 1B). By contrast, *PTEN*-altered tumors were significantly enriched for co-alterations in genes such as *TP53* and *ZFHX3*^30^, as well as *TMPRSS2*-*ERG* fusions^31^ (Figures 1B, S1C). Notably, the allelic configuration of *TP53* differed according to *PTEN* status. Among *PTEN*-intact prostate tumors harboring *TP53* missense mutations, the other allele was variably retained or deleted by loss of heterozygosity (LOH). By contrast, TP53 missense mutations in *PTEN*-altered tumors overwhelmingly occurred with LOH of the other *TP53* allele across two independent cohorts (Figure 1C). This suggests selective evolutionary pressure toward specific *TP53* mutational configurations, leading to distinct predicted TP53 tetramer compositions in *PTEN*-altered prostate cancer^32^.

Interestingly, enrichment of *TP53* co-alterations within tumors harboring genomic PI3K pathway alterations, defined as driver alterations in *PTEN*, *PIK3CA*, *PIK3R1*, and/or *AKT1*^17,33^, was most prominent in prostate cancer among common malignancies (Figure 1D). We quantified the frequency of *TP53* alterations in PI3K-altered versus PI3K-intact tumors across cancer types. Among cancer types with at least 1,500 profiled cases, prostate cancer demonstrated the strongest significant enrichment of *TP53* alterations in PI3K-altered tumors (1.78-fold increase), with weaker enrichment observed in non-small cell lung cancer (Figure 1D). By contrast, no such enrichment was observed pan-cancer, while TP53 alterations were significantly depleted in PI3K-altered tumors in multiple malignancies, including breast, endometrial, ovarian, and colorectal cancers (Figures 1D, S1D). These findings suggest that co-evolution between *TP53* and PI3K-pathway alterations is unusually prominent in prostate cancer.

### Stochastically Emergent cell lines capture evolutionary heterogeneity in PTEN-altered prostate cancer

Understanding how *PTEN*-altered prostate cancer evolution shapes AKTi response remains challenging because relevant models are scarce. LNCaP represents the sole AR+ *PTEN*-altered prostate cancer cell line in CCLE, and it lacks the co-evolved *TP53* alterations frequently observed in *PTEN*-altered patient tumors. To address this limitation, we harnessed tumor evolution to establish 18 heterogeneous cancer cell lines. We began with a non-malignant prostate organoid line harboring a CRISPR-engineered *Pten* knockout (*Pten^KO^*) (Figure 2A). Because subcutaneous implantation of *Pten^KO^* prostate organoids is insufficient for murine tumorigenesis, we applied our “Stochastically Emergent” approach by inducing high mutational heterogeneity via *Msh2^KO^.* The resulting *Pten^KO^;Msh2^KO^* organoid cultures, termed “pregrafts”, were subsequently implanted subcutaneously and yielded distinct Stochastically Emergent Tumors (SETs)^30^. From 18 independent SETs, we derived 18 Stochastically Emergent cell lines (SELs; Figure 2A). Despite *Msh2*-driven mutagenesis, the *Pten*-deleted SELs had a median mutational burden of 15.5 mutations/Mb, significantly lower than three of four AR+ CCLE prostate cancer cell lines and approximately an order of magnitude lower than LNCaP (∼140 mutations/Mb; Figure 2B).

**Figure 2:**
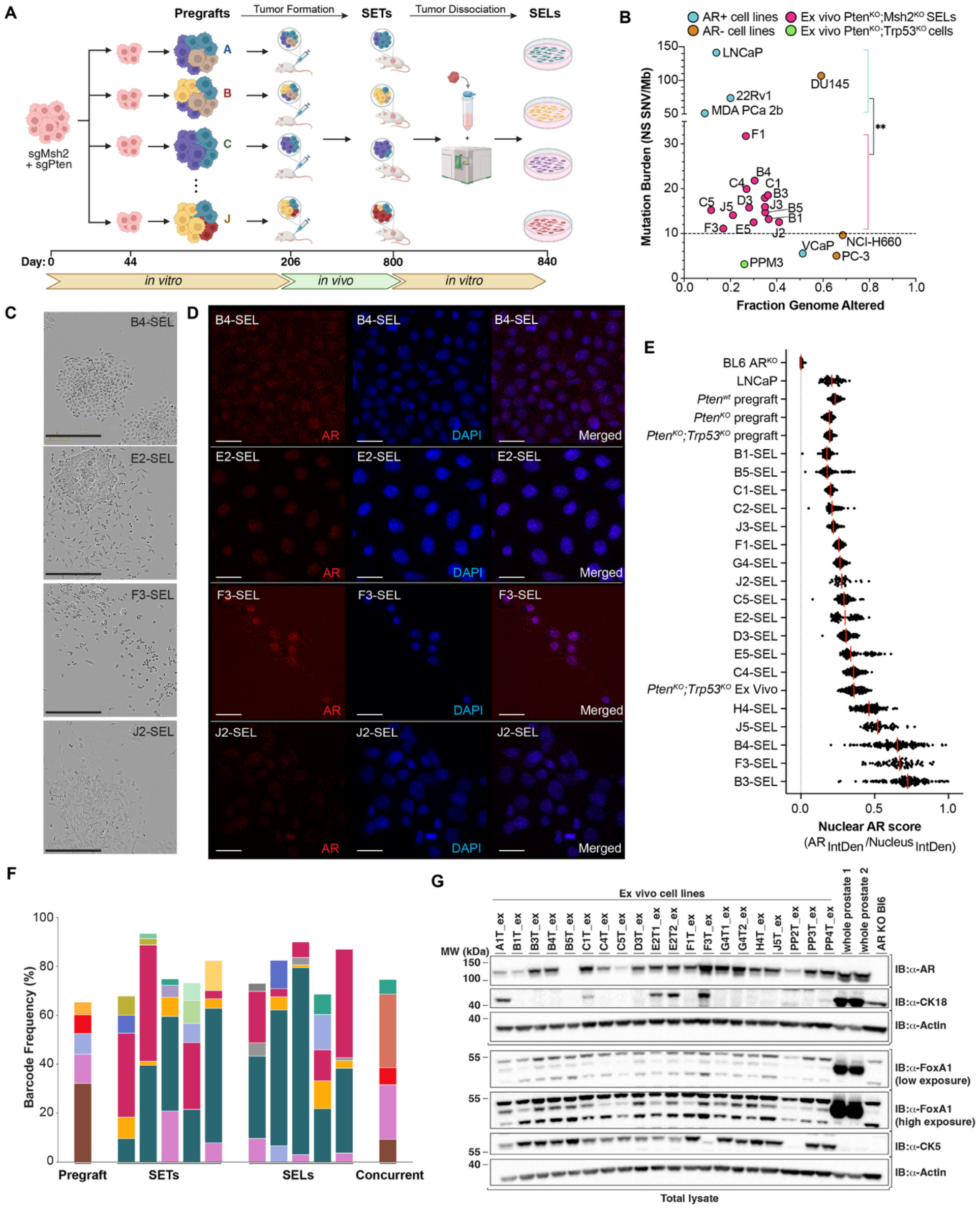
Stochastically Emergent cell Lines (SELs) capture the in vivo evolutionary heterogeneity of *Pten*-deleted prostate cancer. **A.** Schematic representing the generation of the SEL platform by consecutive in vitro expansion, in vivo tumor evolution, and *ex vivo* culturing of *Pten^KO^;Msh2^KO^* prostate organoid cells. **B.** Mutational burden shown by mutation burden (non-synonymous SNV/Mb) versus fraction of genome altered (FGA). Established human prostate cancer cell lines are shown as references. Statistical significance was assessed by a two-sided Mann-Whitney U test. **C.** Representative brightfield images (IncuCyte S3) depicting diverse cell morphology in different SELs. Scale bars: 400 µm. **D.** Representative confocal microscopy images of AR staining, shown in red, in several SELs. Nuclei were counterstained with DAPI (blue). Scale bars: 30 µm **E.** Quantification of nuclear AR signals in all the SELs and pregraft controls. A murine prostate organoid cell line with *AR* knocked out (BL6 AR^KO^) was used as a negative control. A Kruskal-Wallis non-parametric one-way ANOVA with Dunn’s post hoc test was used to assess differences in mean nuclear AR intensities between cell lines (Table S1). **F.** Visualization of the top 5 barcode lineages within each sample. SETs were derived from a common pregraft, and SELs from different SETs. During in vivo tumor evolution, a portion of the pregraft cells was “concurrently” maintained exclusively in vitro to assess the effect of time on lineage distribution. **G.** Western blot showing comparison of AR, CK18, FoxA1, and CK5 protein levels in total cell lysates from *Pten^KO^;Msh2^KO^* ex vivo lines and *Pten^KO^;Trp53^KO^* (PP) immediately after isolation. Whole murine prostate lysate and normal prostate epithelial cells with an *AR^KO^* are shown as a reference.

Mutational heterogeneity among *Pten*-deleted SELs was accompanied by marked phenotypic diversity. F3-SELs displayed a small, rounded morphology, whereas J2-SELs exhibited an elongated, spindle-like appearance (Figures 2C, S2). Intra-line variation was exemplified by E2-SELs, which contained mixed cobblestone-like and spindle-like populations. Because dynamic AR activity is a defining feature of prostate cancer evolution and therapeutic response, we next assessed nuclear AR localization across SELs^36^. The degree of nuclear AR varied substantially between lines (Figures 2D, 2E, S3). Several SELs, including B3-SEL and B4-SEL, also demonstrated marked cell-to-cell variation in nuclear AR localization (Figure 2E). Together, these findings establish SELs as an in vitro platform for interrogating phenotypic diversity within AR+ *Pten*-deleted prostate cancer.

To test whether SEL diversity emerged through in vivo tumor evolution, rather than stochastic drift during in vitro culture, we generated an independent cohort of DNA-barcoded prostate SETs in which individual pregraft cells were uniquely labeled for lineage tracing. Derivative SEL lineages diverged substantially from their parental pregrafts while remaining similar to their matched in vivo SETs (Figure 2F). By contrast, a “concurrent” population maintained exclusively in vitro evolved differently from the in vivo-exposed populations, retaining lineage distributions closer to its original pregraft state (Figure 2F). These findings indicate that SEL mutational diversity reflects evolutionary selection occurring during in vivo tumorigenesis rather than time-dependent drift during in vitro propagation. Consistent with this, SELs exhibited a broad range of AR and prostate lineage marker protein levels (Figure 2G), in contrast to the homogeneous levels observed in their corresponding pregrafts (Figure S4). Collectively, these findings demonstrate that in vivo evolution of *Pten*-deleted prostate cancer generates biologically distinct cell states that can be captured as a diverse panel of cell lines, creating a tractable platform for functional assessment of candidate therapeutic strategies.

### Therapeutic interrogation of evolutionarily distinct SELs reveals AKTi response associates with Trp53 mutation class

Having established 18 new and distinct AR+ *Pten*-deleted prostate SELs and matched control lines, we next applied our strategy for evolution-informed therapy interrogation to identify determinants of AKTi response. SELs and control lines were treated in vitro with capivasertib (AKTi), the ARPI enzalutamide, or the combination, and proliferation was quantified by live-cell microscopy (Figures 3A, S5A). In contrast to clinical trials that rely on cohort-level comparisons across heterogeneous patients, each SEL was subjected to all three treatment conditions, enabling within-line therapy interrogation. Consistent with their phenotypic diversity, SELs demonstrated a broad range of drug sensitivities. Enzalutamide was most effective in D3-SEL, whereas AKTi-based treatment produced the strongest growth inhibition in J2-SEL and F3-SEL (Figures 3B, S5A). Combination AKTi+ARPI treatment revealed variable degrees of synergy across individual SELs (Figure S5B).

**Figure 3:**
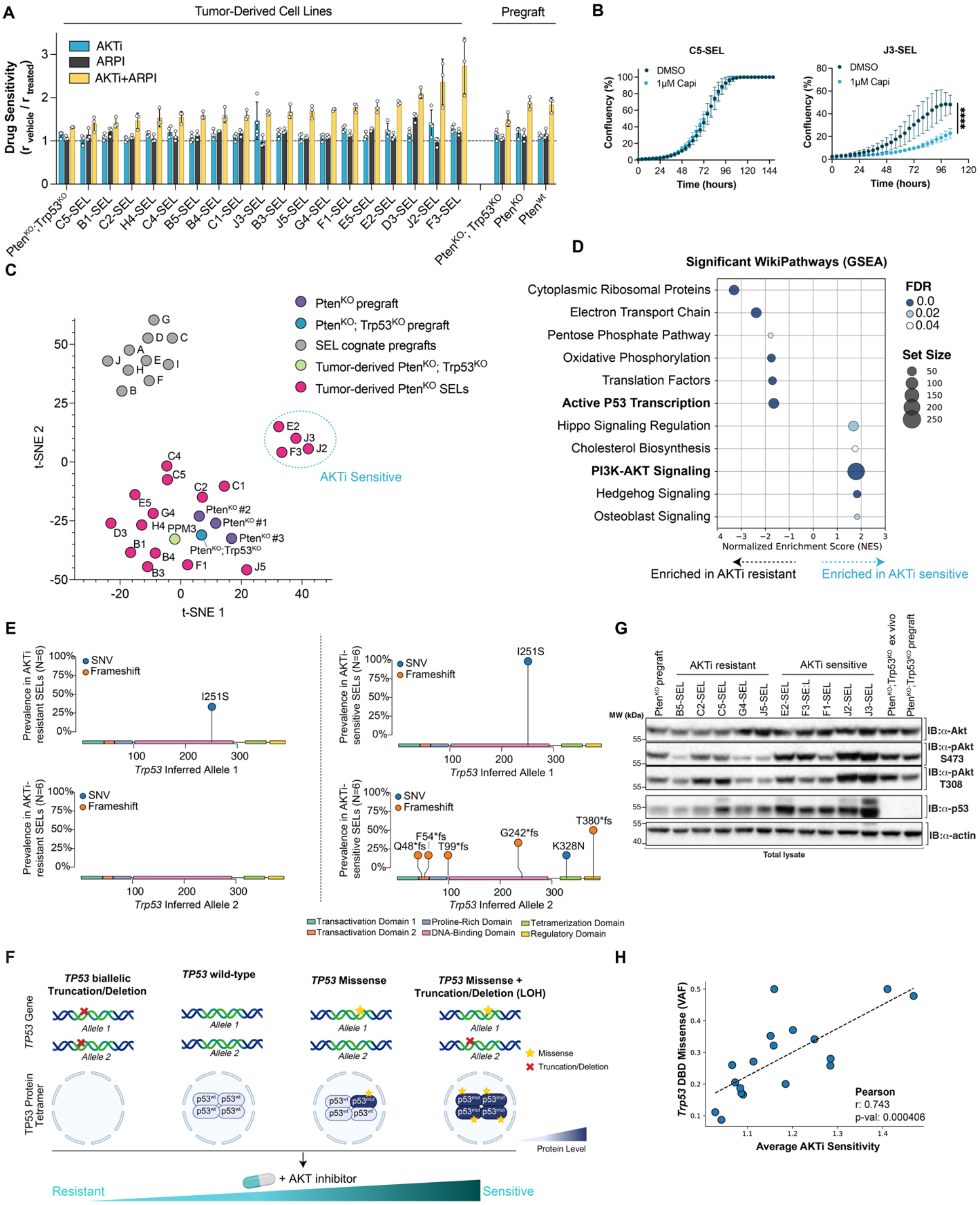
Sensitivity to AKT inhibition varies across evolutionarily distinct SELs and correlates with *Trp53* missense mutations. **A.** SELs showed a range of drug sensitivities when treated in vitro. SELs were treated with 1 µM capivasertib (AKTi), 10 µM enzalutamide (ARPI), or a combination of both. Live-cell imaging using an IncuCyte S3 was performed to follow up growth kinetics. The exponential growth rate (r) for each condition was quantified by fitting a logistic growth curve to the data. Inhibition of growth speed was used as a readout of drug sensitivity. **B.** IncuCyte growth curves of a representative experiment (n = 4 technical replicates with standard deviation) for C5-SEL and J3-SEL treated with DMSO (vehicle) or AKTi (capivasertib, 1 µM). Significant differences in growth parameters (N_0_, r) determined by the Extra sum-of-squares F test. **C.** t-SNE analysis of bulk RNA sequencing data derived from treatment-naïve SELs, their cognate pregrafts, and control cell lines. **D.** GSEA pathway analysis performed on two groups of SELs (*n = 5*) stratified by AKTi response, as in panel **A.** Curated significant WikiPathways are visualized (full set in Figure S6). **E.** Lollipop plot representation of clonal (variant allele frequency > 0.20) *Trp53* mutations identified in bulk exome sequencing of treatment-naïve SELs. Data for two groups of SELs (*n = 6*), stratified by AKTi response, are visualized. **F.** Schematic of the proposed model linking TP53 allelic configuration, p53 tetramer composition, and AKT inhibitor sensitivity. **G.** Immunoblots showing comparison of total AKT, phospho-AKT Ser473, phospho-AKT Thr308, and Trp53 of total cell lysates from SELs stratified by AKTi-response (*n = 5*). Pregraft lines are shown as a reference. **H.** Pearson correlation analysis of the variant allele frequency of all *Trp53* DNA-binding domain (DBD) missense mutations (y-axis) and the average AKTi sensitivity (x-axis).

We profiled the pre-treatment transcriptomes of heterogeneous SELs and control lines to identify baseline features associated with AKTi sensitivity. The transcriptomes of the most AKTi-sensitive SELs clustered together, distinct from those of other SELs, their cognate pregrafts, and control cell lines (Figure 3C). Differential gene expression analysis followed by gene set enrichment analysis (GSEA) revealed significant enrichment of PI3K–AKT signaling among AKTi-sensitive transcriptomes (Figures 3D, S6A). Three AKTi-sensitive SELs were also among the five most sensitive lines to combined AKTi+ARPI treatment, and pathway enrichments were concordant between AKTi- and AKTi+ARPI-sensitive states (Figures S6A, S6B; Tables S2, S3). SELs most resistant to AKTi+ARPI therapy demonstrated significant enrichment of mTORC1 hallmark signaling (Figure S6D), a pathway previously implicated in resistance to PI3K–AKT inhibition in both breast^37,38^ and prostate cancer^39^. Together, these findings indicate that AKTi sensitivity and resistance emerge within distinct transcriptional states in *Pten*-deleted prostate cancer lines, prompting investigation of the underlying genomic features that define these subsets.

To identify features associated with differential AKTi response, we integrated SEL transcriptional profiling with mutational analysis of the pre-treatment samples. Canonical wild-type p53 transcriptional activity was significantly depleted among AKTi-sensitive lines (Figure 3D), prompting further examination of *Trp53* mutational status. Strikingly, the six most AKTi-sensitive SELs each harbored at least two predominant *Trp53* alterations (variant allele frequency > 0.2), whereas the majority of AKTi-resistant SELs lacked predominant *Trp53* alterations (Figure 3E; Table S4). Long-read nanopore sequencing further resolved distinct allelic configurations among AKTi-sensitive SELs (Table S5). One inferred *Trp53* allele consistently harbored a p.I251S missense mutation within the DNA-binding domain, predicted to impair DNA binding while preserving oligomerization^32,40,41^. Murine *Trp53* p.I251S corresponds to the pathogenic, dominant-negative human *TP53* p.I254S mutation observed in patients^42–44^. The second allele in AKTi-sensitive SELs predominantly acquired truncating frameshift alterations (Figure 3E). Collectively, these findings suggest that AKTi-sensitive SELs possess a *Trp53* allelic configuration characterized by a DNA-binding domain missense allele and disruption of the second allele. This configuration is predicted to yield p53 tetramers composed predominantly of DNA-binding missense-mutant subunits, analogous to the predicted protein state of *TP53* missense-plus-LOH patient tumors (Figure 3F).

Notably, none of the AKTi-sensitive SELs harbored only frameshift *Trp53* alterations. Consistent with this, the genetically engineered *Pten^KO^*;*Trp53^KO^* control was the most AKTi-resistant tumor-derived line tested (Figure 3A), supporting a distinction between mutant p53 and complete loss of Trp53 in AKTi sensitivity. AKTi-sensitive SELs exhibited higher p53 protein levels (Figure 3G), consistent with the established stabilization of TP53 DNA-binding domain missense mutants^45,46^. By contrast, wild-type p53 undergoes rapid turnover, principally by Mdm2. These SELs also exhibited increased AKT phosphorylation (Figure 3G), concordant with their transcriptional enrichment of PI3K-AKT signaling (Figure 3D). To determine whether the abundance of the missense-mutant Trp53 allele quantitatively tracked with therapeutic response, we examined variant allele frequency across all SELs. AKTi sensitivity significantly correlated with the variant allele frequency of observed *Trp53* DNA-binding domain missense mutations (Figure 3H), but not with that of *Trp53* frameshift mutations (Figure S6E). Together, these findings indicate that AKTi sensitivity is associated with the presence of stabilized missense-mutant p53 proteins, whereas p53-null SELs are AKTi-resistant.

### TP53 mutation class predicts clinical benefit from AKT inhibition in metastatic prostate cancer

To determine whether the *TP53* mutational configurations observed in our preclinical setting were also clinically relevant, we leveraged molecular profiling and clinical outcomes from the IPATential150 phase III trial of metastatic androgen pathway modulation-resistant (APMR) prostate cancer treated with abiraterone ± the AKTi ipatasertib, in collaboration with Genentech^18,19^. Baseline characterization of the cohort showed that the spectrum and distribution of baseline *TP53* alterations were comparable between treatment arms (Figure 4A). Recent work by Shah et al.^47^ identified an AKT-associated transcriptional signature. Across the IPATential150 biomarker-evaluable cohort, only *TP53* missense tumors exhibited significantly higher AKT signature scores than tumors with no mutation detected (NMD) in *TP53* (Figure 4B). This increase was corroborated in the SU2C metastatic cohort^34^ (Figure 4C). Applying the patient-derived AKT transcriptional signature to SELs similarly demonstrated enrichment of AKT signaling in the Trp53 missense-mutant configurations associated with AKTi sensitivity, most commonly a missense mutation together with a frameshift mutation in the other allele (Figures S7A, S7B). Prior studies have demonstrated that mutant p53 proteins can directly interact with AKT and enhance PI3K-AKT signaling^48^. We therefore tested whether this interaction was recapitulated in human prostate cancer cells. Co-immunoprecipitation studies in *TP53*-mutant VCaP cells demonstrated an interaction between mutant *TP53* and AKT (Figure S7C), providing a potential mechanistic link to the enhanced AKT signaling state observed in patients with *TP53* missense-mutant tumors.

**Figure 4:**
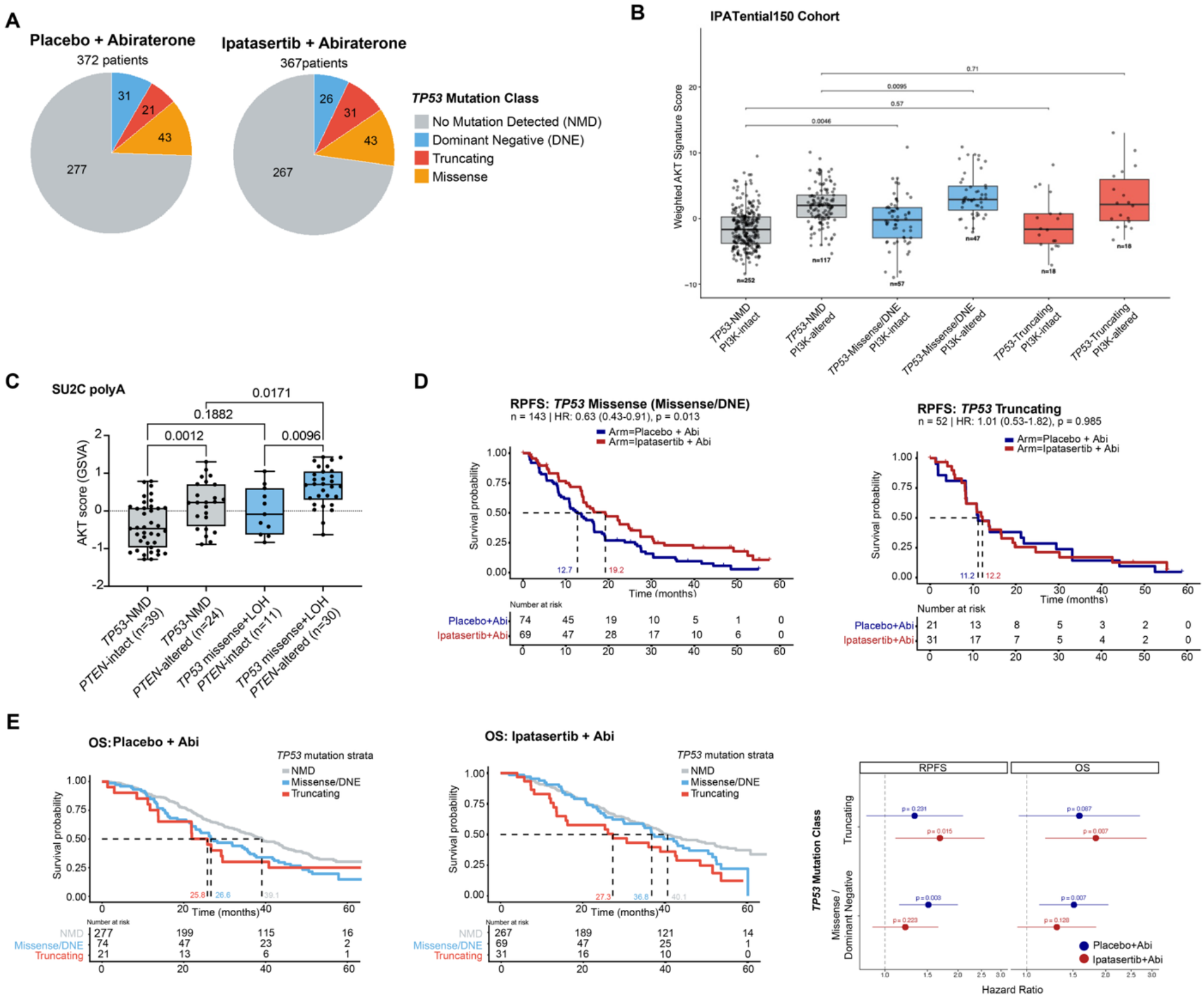
*TP53* mutation class stratifies AKT signaling and outcomes following AKT inhibitor treatment in metastatic prostate cancer. **A.** Overview of *TP53* alterations in the IPATential150 cohort. **B.** Weighted AKT expression signature scores in metastatic prostate cancer patients of IPATential150 cohort, stratified by PI3K (*PTEN, AKT1,* and/or *PIK3CA* alterations) and *TP53* alterations. Significance was assessed using the Wilcoxon rank-sum test for pairwise comparisons. **C.** Weighted AKT expression signature scores in metastatic prostate cancer patients of SU2C cohort, stratified by *PTEN* and *TP53* alterations. Statistical significance was assessed using one-way ANOVA followed by Sidak’s multiple-comparisons post hoc test. **D.** Kaplan–Meier analysis of radiographic progression-free survival (RPFS) in participants from the IPATential150 trial treated with abiraterone plus placebo (Placebo+Abi) or abiraterone plus ipatasertib (Ipatasertib+Abi). Stratified Kaplan–Meier curves for *TP53* mutation states are shown. Hazard ratios (HRs) and 95% confidence intervals (CI) were estimated using Cox proportional hazards regression with treatment arm as the primary covariate. **E.** Kaplan–Meier estimates of Overall Survival (OS) in the IPATential150 cohort stratified by *TP53* status. Differences in OS between *TP53*-mutant and *TP53*-intact participants were assessed using Cox proportional hazards regression, with the *TP53*-intact group as the reference for HR estimation.

We next investigated whether the *TP53* mutation class similarly stratified AKTi response in patients. Among patients with *TP53* missense mutations, ipatasertib-treated patients demonstrated significantly prolonged radiographic progression-free survival (RPFS) compared to placebo-treated patients (HR 0.63 95% CI 0.43-0.91), with median RPFS increasing from 12.7 to 19.2 months (Figure 4D). In contrast, in patients harboring *TP53* truncating or deletion alterations, ipatasertib was not associated with improvement in RPFS (HR 1.01 95% CI 0.53-1.82) (Figure 4D). Patients with no mutation detected in *TP53* demonstrated an intermediate HR (0.78 CI 0.65-0.95) (Figure S7D). Overall survival showed a similar pattern with ipatasertib, although neither treatment comparison reached statistical significance: *TP53* missense patients had an HR of 0.76 (95% CI 0.51–1.13) whereas *TP53* truncating/deletion patients had an HR of 1.01 (95% CI 0.53–1.94); *TP53* NMD patients again demonstrated an intermediate HR 0.87 (95% CI 0.70-1.09) (Figure S7E). Furthermore, *TP53* missense patients had poor baseline survival comparable to *TP53* truncation/deletion patients, but with ipatasertib their survival was no longer significantly different from *TP53* NMD patients (Figures 4E, S7F). By contrast, *TP53* truncation/deletion remained associated with significantly worse survival despite ipatasertib treatment (Figures 4E, S7F). Notably, this distinction between *TP53* missense and truncating/deletion tumors emerged without stratification by PI3K pathway alteration, suggesting *TP53* mutation class may provide predictive information beyond PI3K status.

Collectively, our findings support a model in which distinct *TP53* mutation classes define biologically and therapeutically divergent states within *PTEN*-altered prostate cancer. Although *TP53* missense mutations are associated with aggressive clinical behavior and poor baseline prognosis, these tumors also harbor stabilized missense-mutant p53 protein, exhibit enhanced PI3K-AKT signaling, and demonstrate increased responsiveness to AKT inhibition. By contrast, *TP53* truncation/deletion states retain poor prognosis while remaining relatively insensitive to AKTi. These results suggest that *TP53* mutation class distinguishes prognostic risk from therapeutic vulnerability and predicts response to AKT inhibition in *PTEN*-altered prostate cancer. Together, these findings provide a clinically actionable approach for patient stratification.

## Discussion

In this study, we developed a strategy for evolution-informed therapy interrogation to identify determinants of AKT inhibitor response in *PTEN*-altered prostate cancer. To overcome the scarcity of conventional models, we harnessed tumor evolution to establish 18 new, heterogeneous AR+ *Pten*-deleted prostate cancer cell lines. These SELs preserve the phenotypic and mutational diversity that emerges during in vivo tumor evolution, enabling systematic interrogation of evolutionarily distinct states. Using this approach, we found that Pten deletion alone did not uniformly confer AKTi sensitivity. Instead, SELs harboring *Trp53* missense mutations accompanied by disruption of the other allele, a configuration analogous to *TP53* missense-plus-LOH states observed in patient tumors, showed enhanced AKT signaling and increased AKTi sensitivity. Importantly, these findings mirrored molecular and clinical observations in human prostate cancers, including enhanced AKT signaling and greater benefit of AKT inhibition among patients with *TP53* missense tumors^19,49^. Together, these findings demonstrate that evolution-informed therapy interrogation can uncover clinically relevant signaling dependencies not captured by the limited diversity of conventional prostate cancer models.

The evolution of *Pten*-deleted tumors recurrently selected *Trp53* DNA-binding domain missense mutations. Because these missense-mutant p53 proteins preserve protein expression and oligomerization while disrupting canonical transcriptional activity, many have been shown to exhibit gain-of-function properties that distinguish them from complete *TP53* loss^50–52^. Prior studies have shown that missense-mutant p53 can directly enhance AKT signaling, providing a potential mechanistic link between *TP53* missense states, elevated PI3K–AKT pathway activity, and enhanced AKTi sensitivity^48^. Consistent with this mechanism, we recapitulated the interaction between mutant p53 and AKT in *TP53*-mutant prostate cancer cells, although the precise molecular basis linking mutant p53 to the AKT inhibitor response remains incompletely defined. Together, these findings support a model in which *TP53* mutation class shapes evolutionary trajectories toward distinct signaling states with differential dependence on PI3K–AKT pathway activity.

More broadly, our findings challenge the common treatment of *TP53* alterations as a single biological state. This distinction is particularly important because missense mutations predominate in human tumors^53^, yet are frequently modeled or analyzed together with truncating mutations and TP53 loss. Emerging studies across cancer types have linked different TP53 mutation classes to differential therapy responses, including EGFR inhibition in colorectal cancer^54^, CDK4/6 inhibition in *TP53*-mutant hematopoietic systems^55^, platinum-based chemotherapy in small-cell lung cancer^56^, and immunotherapy in KRAS-driven lung adenocarcinoma^57^. Here, we extend these observations to AKT inhibition, where *TP53* missense tumors showed greater benefit from AKT inhibition, despite the well-established association of missense *TP53* alterations with poor prognosis and aggressive disease biology^58–62^. Together, these findings support the prospective evaluation of TP53 mutation class, alongside PTEN status, as a biomarker for patient stratification in future trials of AKT inhibition.

Several limitations of this study should be acknowledged. Although SELs preserve evolutionarily selected tumor states, therapeutic interrogation was performed in two-dimensional culture conditions that do not fully recapitulate the architectural and microenvironmental complexity of prostate tumors in vivo. In addition, accelerated mutational diversification driven by *Msh2* inactivation may not fully capture the genomic stability of *PTEN*-altered prostate cancers, although the mutational burdens of SELs remained substantially lower than those of many commonly used prostate cancer cell lines. Clinical analyses of *TP53* mutation subclasses were also limited by the relatively small number of patients with missense *TP53* configurations within existing AKTi trials. Moreover, our clinical analysis of ipatasertib was performed in APMR prostate cancer, whereas capivasertib was recently approved in APMS disease. Whether *TP53* mutation class similarly stratifies AKTi response across these distinct clinical states remains unknown. Despite these limitations, experimentally evolved SEL states consistently mirrored signaling and therapeutic patterns observed across independent patient datasets and clinical trial cohorts. Collectively, our findings identify *TP53* mutation class as a determinant of AKT inhibitor response in *PTEN*-altered prostate cancer and demonstrate how evolution-informed therapeutic interrogation can uncover clinically actionable vulnerabilities concealed within tumor heterogeneity.

## Author Contributions

L.H. and R.B. conceptualized the study. L.H., R.N., W.S., S.H., V.L., and J.C. developed the methodology. L.H., S.H., V.L., J.C., J.C.M., and K.H. conducted the experiments featured in this manuscript. L.H., R.N., W.S., S.H., and J.C. performed analysis of experimental and sequencing data. L.H., R.N., W.S., S.H., V.L., and J.C. visualized the data. L.H. and R.B. secured funding for this project and administered it. R.N., K.S., D.Q., and R.A. provided clinical data resources. R.B., K.S., D.Q., and R.A. provided project feedback. L.H., W.S., and R.B. wrote the manuscript, and all other co-authors provided edits where necessary. We have a U.S. patent application related to this work (63/765,931).

## Acknowledgments

We are grateful to the cancer patients whose profiling and contributions made this work possible. The sequencing was performed at the UCSF CAT, supported by UCSF PBBR, RRP IMIA, and NIH 1S10OD028511-01 grants. Schematics were created in BioRender. R.B. is supported by National Institutes of Health grants DP2-CA290244 and K08CA226348, American Cancer Society grant RSG-22-021-01-CDP, US Department of Defense grants PC220482 and PC141542, Prostate Cancer Foundation grant 16YOUN01, the Benioff Initiative for Prostate Cancer Research, and the Bakar Aging Research Institute. L.H. is supported by the UCSF Prostate Cancer Program Pilot Research Award and the B.A.E.F. postdoctoral fellowship.

## Methods

### Key Resource Table

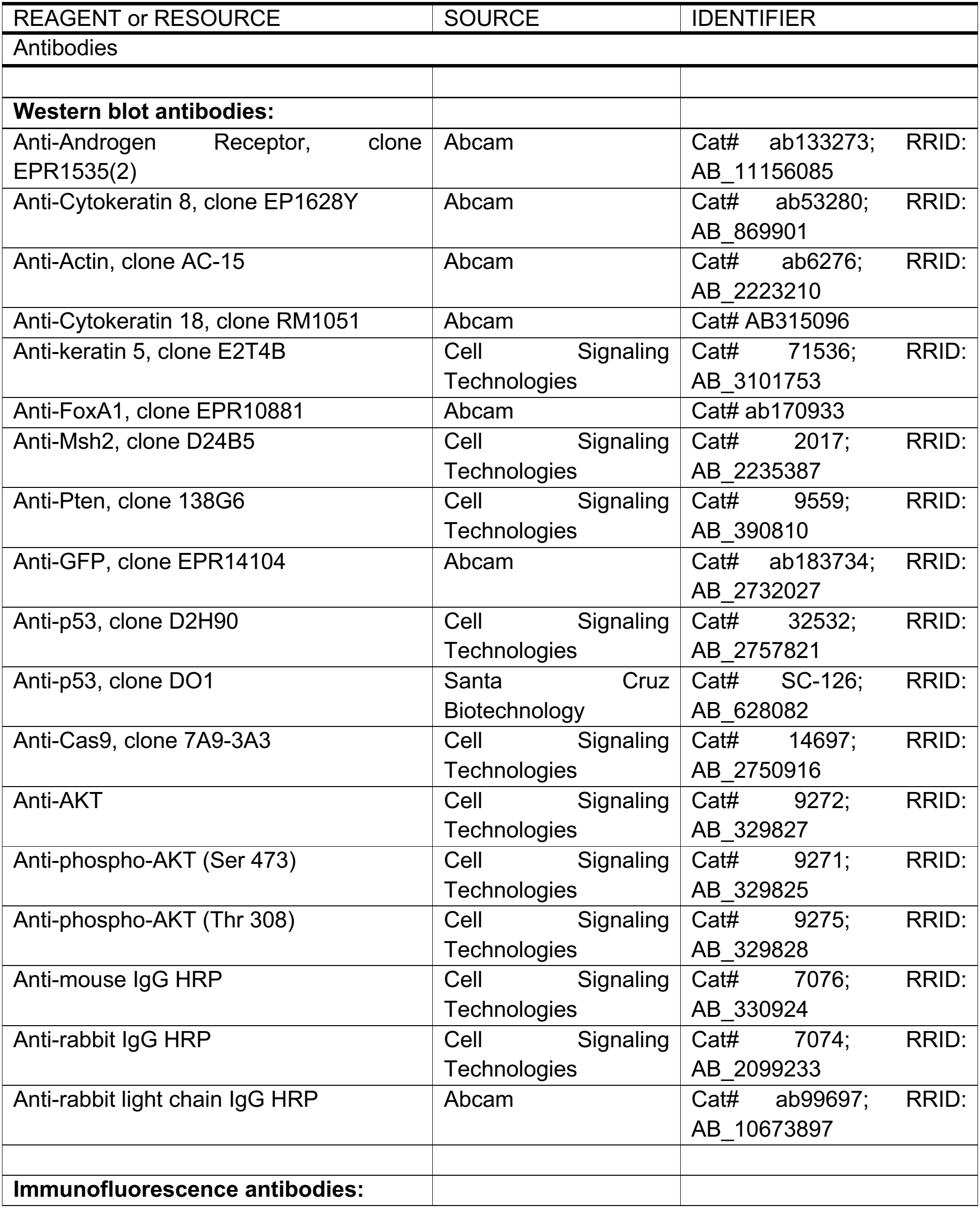
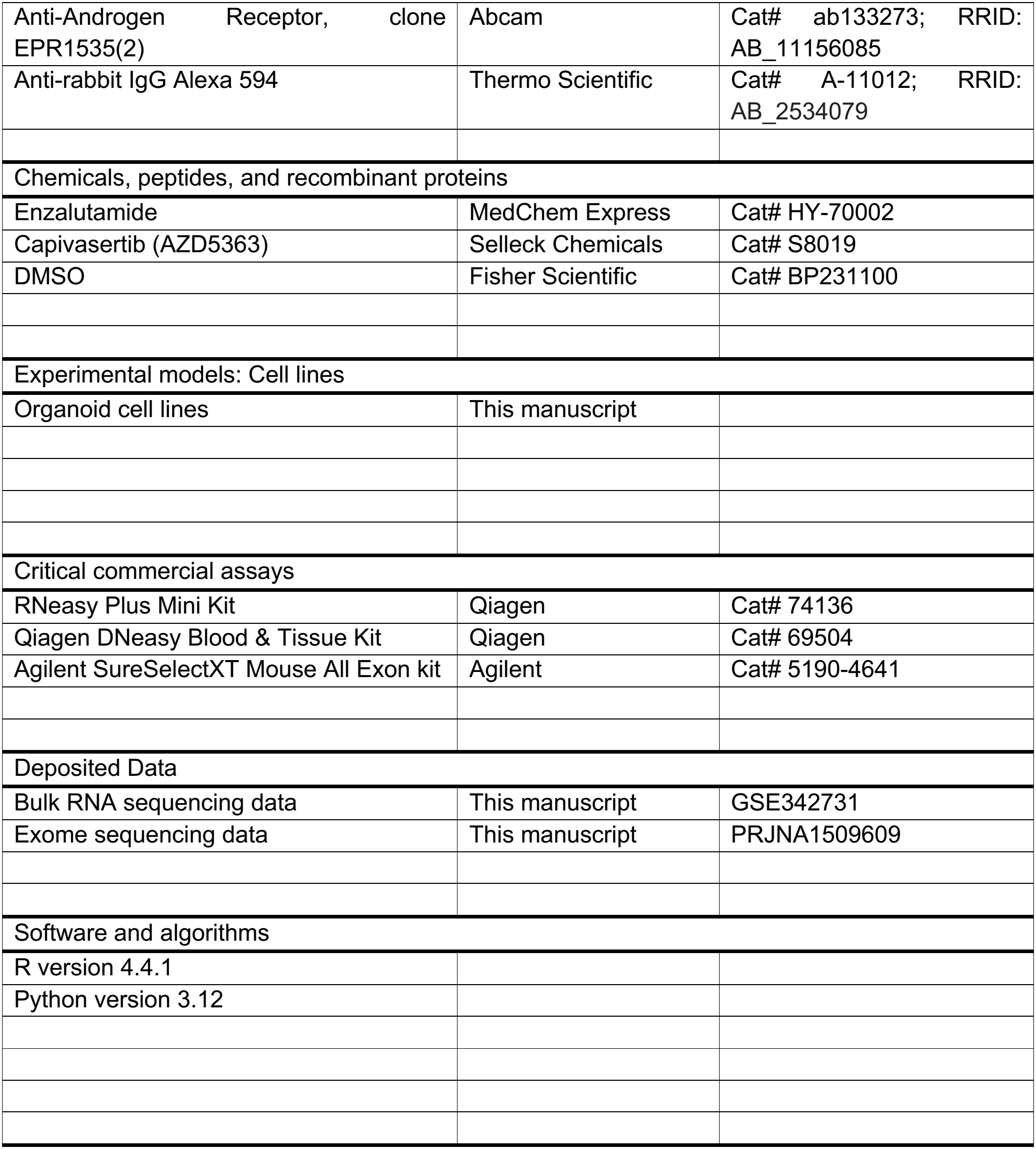

## Resource availability

### Lead contact

Further information and requests for resources and reagents should be directed to and fulfilled by the Lead Contact, Prof. Rohit Bose.

### Materials availability

Materials from this study are available upon request.

### Data and code availability

Publicly available patient and patient-derived cell line datasets were obtained from the cBioPortal for Cancer Genomics (https://www.cbioportal.org/)^63^. The analyzed datasets include the MSK-CHORD (MSK Nature 2024), MSK-IMPACT 50K Clinical Sequencing Cohort (MSK Cancer Cell 2026), Metastatic Prostate Adenocarcinoma (SU2C/PCF Dream Team, PNAS 2019), and the Cancer Cell Line Encyclopedia (Broad, 2019)^27^. All high-throughput bulk RNA-seq data generated from murine prostate pregrafts and tumor-derived cell lines in this study have been deposited in the NCBI Gene Expression Omnibus under the accession number GSE342731. Bulk exome sequencing was deposited as Sequence Read Archive under accession PRJNA1509609. No original code was generated in preparation for this publication. Existing R packages used to analyze the data presented are detailed in the relevant sections of the STAR Methods.

## Experimental model and study participant details

### Cell lines and reagents

#### Generation of Pten-null Stochastically Emergent Lines (SELs)

Pten-null SELs were generated by applying the following workflow. Experimental details are outlined in the indicated STAR Method sections.

i. Mismatch repair deficiency was induced in *Pten*-null prostate organoid cells through knockout of Msh2 (STAR Methods: CRISPR/Cas9 Gene Editing)
ii. The *Pten^KO^;Msh2^KO^* cells were split into 10 independent cultures (A - J) and subsequently passaged for 162 days (5.5 months) in vitro to induce genetic heterogeneity. In vitro lines are referred to as ‘pregrafts’ in this manuscript. (STAR Methods: passaging of organoid cells)
iii. The independent *Pten^KO^;Msh2^KO^* prostate organoid cultures were subcutaneously injected in C.B-17 SCID (CB17SC-M, Taconic) mice, and tumor growth was monitored closely (STAR Methods: in vivo organoid allografts)
iv. At the humane endpoint, mouse tumors were harvested and digested to extract ex vivo cell lines (STAR Methods: Ex vivo cell line isolation).

#### Human Prostate Cell Lines

LNCaP and VCaP cells were obtained from the American Type Culture Collection (ATCC) and were maintained in RPMI (Gibco, 11875093) or DMEM (Cytiva, SH30022.01) containing 10% FBS, respectively. Cells were propagated in a Binder CO2 incubator controlled at 37°C and 5% CO2 and were confirmed to be free of mycoplasma using a Lonza detection kit (Lonza, LT07-318).

### Sex as a biological variable

Our study focuses on prostate cancer. Therefore, only male mice and male patients were examined.

### Method Details

#### CRISPR/Cas9 Gene Editing

To generate the parental *Pten^KO^;Msh2^KO^* murine prostate organoid cells, we first isolated prostate organoid cells from the Rosa26-Cas9 knockin mouse (Strain 024858, JAX^64^) and induced Cas9 expression through infection with an adenovirus-Cre. Viral infection also resulted in Egfp expression as Cas9 and Egfp were linked by a p2A sequence. Subsequently, Cas9-positive prostate organoid cells were transduced with a pCRISPRia-v2 lentiviral vector (Addgene, plasmid #84832) containing specific single-guide RNA sequences for additional gene knockouts, i.e. Pten and Msh2. Single-guide RNA sequences for Pten and Msh2 knockout were 3’-CCUCCAAUUCAGGACCCACG-5’ and 3’-GATCTCAACCGGTTACTGAA-5’, respectively. For *Pten^KO^;Trp53^KO^* the same method was used with 3’-AACAGATCGTCCATGCAGTG-5’ single-guide RNA targeting Trp53.

#### Passaging of organoid cells

All murine prostate organoid cell lines were grown on collagen-coated plates (collagen I Sigma-Aldrich, C3867-1VL) in Complete Mouse Organoid Medium (CMOM). CMOM was freshly prepared every week by adding the following supplements to Advanced DMEM/F12 (Gibco, 12634010): 2% B-27™ Supplement (Gibco, 17504044), 1.5mM N-Acetyl L-Cysteine (Sigma, A9165-100g), 10mM HEPES (Teknova, H1030), 1% Glutamax (Gibco, 35050061), 1% Penicillin/Streptomycin (Gibco, 15070063), 10% Noggin conditioned media, 5% R-spondin conditioned media, 1nM Dihydrotestosterone (Sigma-Aldrich, D-073-1mL), 200nM of A83-01 (Selleck Chemicals, S7692), 50ng/mL EGF (PeproTech, 315-09), and 10 µM of Y-27632 dihydrochloride (Selleck Chemicals, S1049). Cells were passaged when 90% - 95% confluent by using TrypLE Express Enzyme (Gibco, 12605010). Cells were propagated in a Binder CO2 incubator controlled at 37°C and 5% CO2 and were confirmed to be free of mycoplasma using a Lonza detection kit (Lonza, LT07-318).

#### In vivo organoid allografts

For organoid allografts, 2 million organoid cells were injected subcutaneously on bilateral flanks of 8-10 weeks old C.B-17 SCID (CB17SC-M, Taconic) males in 50:50 Matrigel:CMOM (Growth Factor Reduced Matrigel, Corning, 356231). Tumor growth was monitored weekly by caliper measurements. Volume was calculated as 0.5 * (length) * (width)^2^. All animal care and experimental procedures were performed in accordance with the protocol approved by the University of California, San Francisco Institutional Animal Care & Use Committee (#AN205866-00A).

#### Ex vivo cell line isolation

Freshly dissected tumors of 50-100 mg were minced to approximately 2-3 mm^3^ pieces and digested with 5 ml of 2.4 mg/ml Collagenase A (Sigma, 10103576001) and 1 ml of 10 mg/ml DNase I (Sigma, 10104159001) in DMEM supplemented with 1% Pen/Strep and 0.5% Amphotericin B (Gibco, 15290018) at 37°C with agitation for 1 to 2 hours. Subsequently, 2 ml of TrypLE Express Enzyme (Gibco, 12605010) was added, and the digestion mixture was incubated at 37°C for 5 minutes. The digestion reaction was stopped with 10% FBS-containing DMEM, and the cells were filtered with a 70 mm strainer. Cells were centrifuged at 200xg for 5 min, resuspended in CMOM, and cultured as the organoids above.

#### Sorting of ex vivo cell lines

To ensure maintenance of only prostate tumor cells in vitro, the isolated ex vivo cell lines were sorted for Egfp. Cell pellets were collected by TrypLE Express and subsequent centrifugation at 200g for 5 minutes. Then, cells were resuspended in Hanks’ Balanced Salt Solution (Thermo Scientific, 14175103) containing 1% Pen/Strep and 1% Fetal Bovine Serum. 1µg/mL DAPI (4’,6-diamidino-2-phenylindole) was added to the cell suspension as a live/dead stain before sorting. The batch reports with the gating strategy for sorting of all the lines can be found in the supplemental file (SEL-sorting-reports). Sorted cells were collected in Advanced DMEM/F12 (Gibco, 12634010) containing 10% FBS, after which they were centrifuged (200g, 5 minutes), resuspended in CMOM, and plated on collagen-coated dishes (STAR Methods: Passaging of organoid cells).

#### In vitro growth assays and quantification

Murine prostate organoid cells were seeded in collagen-coated 96-well (Corning, 356698) plates at a density of 250 or 125 cells/well. Cell proliferation was monitored by live-cell imaging using the IncuCyte S3 (Sartorius, USA). Images were obtained every 4 to 6 hours with a 10X objective for 6 to 7 days. For each time point, the confluency was determined using phase masking in the Sartorius Live Cell Analysis Software (version 2021C). To quantify growth kinetics, a logistic growth curve was fitted, using the following equation:

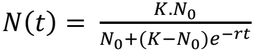

With N(t) the confluence at time t, N_0_ the initial confluence, K the carrying capacity, and r the exponential growth rate. We restricted the model by setting K to 100, as this is the maximal confluence that can be reached in a well.

To determine drug response in vitro, cells were seeded at similar densities, and drugs were added after overnight attachment. Thereafter, cell growth was monitored in an IncuCyte for 7 days. Inhibition of the AR signaling pathway or PI3K/AKT pathway was obtained by treating with 10 µM enzalutamide (MedChem Express, HY-70002) or 1 µM capivasertib (Selleck Chemicals, S8019), respectively. DMSO-treated cells were used as experimental controls for both drugs. We defined drug response as the ratio of the exponential growth rate in untreated versus treated conditions. A ratio larger than 1 can indicate that cells respond to the drug, with a decreased growth rate in the drug-containing condition.

Synergy between the two drugs was assessed by using the Bliss Independence Model^65^. The effect of a drug was quantified as follows:

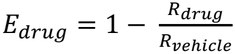

With E the effect of a drug and R the exponential growth rate, derived from the logistic growth curve, for drug-treated and vehicle-treated cells. Subsequently, the expected effect of a combination therapy was calculated as follows:

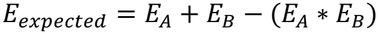

With A and B, two single therapies, i.e. enzalutamide and capivasertib, in this manuscript. The expected effect was compared to the observed effect, measured by treating the cells with a combination of enzalutamide and capivasertib. An observed effect greater than the expected one is an indication of synergy.

#### Immunoblotting

Cells were resuspended in ice-cold 0.5% TNTE lysis buffer (50mM Tris, 150mM NaCl, 0.5% (v/v) Triton X-100, 1mM EDTA) containing 50mM NaF, 10mM Na4O7P2×10H2O, 10mM Na3VO4, 10mM PMSF and protease inhibitor cocktail (Sigma, P8340), as previously described^66^. Lysis was continued on ice for 30 minutes, whereafter lysates were centrifuged at 20,000g at 4°C for 30 minutes. The supernatant was transferred to a clean pre-chilled Eppendorf tube and the protein concentration was determined using the Pierce™ BCA Protein Assay Kit (Thermo Scientific, 23225), used according to the manufacturer’s instructions. If necessary, fractionation of cytosolic and nuclear lysates was performed using NE-PER™ Extraction Reagents as detailed by the manufacturer (Thermo Scientific, 78833). Protein lysates were diluted in NuPage^TM^ 4x LDS Sample Buffer (Thermo Scientific, NP0007) containing 40mM of dithiothreitol (Promega, V3155), and subsequently boiled at 92°C for 5 minutes. Total protein lysates (10-30 µg) were separated using Nupage^TM^ 4-12% Bis-Tris protein gels (Thermo Fisher, NP0323BOX). The proteins were transferred onto a nitrocellulose membrane (Bio-Rad, 1620115) using wet transfer in transfer buffer (Tris-Glycine containing methanol) for 1.5 hours. The blots were blocked with 5% milk in TBST (Tris Buffered Saline containing 0.1% Tween-20) for 1 hour and consecutively probed with primary and secondary antibodies, detailed in the Key Resource Table, dissolved in blocking buffer. Signals were detected with the SuperSignal Dura reagent (Thermo Scientific, 34075).

#### Co-Immunoprecipitation

Cell lysates were prepared as described before (STAR Methods: Immunoblotting). After total protein quantification using BCA, 1-2 mg total protein was incubated with 1 µg of the antibody targeting the bait protein (details in Key Resource Table), in a rotator at 4°C overnight. Samples were centrifuged at 20,000 at 4°C for 30 minutes to remove potential aggregates. To harvest the protein-antibody complexes, 10 µL of magnetic Dynabeads™ Protein G (Thermo Scientific, 10003D) was added to the samples and incubated in a rotator at 4°C for 1 hour. Thereafter, complexes were harvested using the DynaMag magnetic racks. All samples were washed 5 times with ice-cold 0.1% TNTE buffer before resuspending in 1x NuPage^TM^ LDS Sample Buffer containing dithiothreitol and boiling at 92°C for 8 minutes. Interacting proteins were further analyzed by Immunoblotting, as described before.

#### Immunofluorescence and microscopy

Organoid cells were fixed using 4% paraformaldehyde solution (Boston BioProducts, BM-155) for 20 minutes. After 3 washes with PBS, the organoids were permeabilized with 0.1% Triton X-100 solution (Sigma-Aldrich, T8787) in PBS for 20 min. After 3 washes with PBS, followed by blocking with 1% bovine serum albumin solution in PBS, the cells were incubated with the primary antibody (Key Resource Table) diluted 1:100 in 1% BSA-PBS at 4°C overnight. After washing with 1% BSA-PBS, the samples were stained with the secondary antibody diluted 1:1000 in 1% BSA-PBS at room temperature for 2 hours. Organoid cells were washed three times with PBS, followed by staining with DAPI (Sigma-Aldrich, D9542) 1:100,000 in PBS at room temperature for 15 min. Well plates were stored at 4°C until analyzed. When cells were grown on coverslips, the coverslips were mounted using ProLong Gold Antifade Reagent with DAPI (Cell Signaling Technologies, 8961S), and slides were stored at 4°C until imaging. Samples were visualized with a confocal microscope (Leica SP8) with the collection of z-stacks.

#### Image analysis

Images were analyzed and processed with ImageJ for quantifying the nuclear localization of androgen receptor (AR) (nuclear-to-cytosolic ratio) based on fluorescence intensity. Briefly, each image channel z-stack was converted into an 8-bit grayscale image. After generating thresholded images to define the fluorescent signals, binary masks of the nuclei were obtained from DAPI images, and inverted masks were created to cover the region but exclude the nucleus. The AR integrated intensities were measured in these regions. Normalized AR levels were determined by calculating the ratio of integrated intensities of AR and nuclei.

#### Amplicon sequencing and mutation phasing

Long-read Oxford Nanopore Sequencing was employed to phase the Trp53 mutations identified in SELs. Trp53 amplicons were made by converting RNA, isolated using Qiagen’s RNeasy kit (Qiagen, 74106), into cDNA using the Qiagen reverse transcription kit (Qiagen, 205313) with oligo-dT primers. Next, the Trp53 amplicon was amplified using PCR (polymerase chain reaction) using 5’-GCCATGGAGGAGTCACAGTCGG-3’ and 5’-GAGGGGGCTGAGCCCTAGCTA-3’ as forward and reverse primers, respectively. PCR was performed using the KAPA HiFi HotStart ReadyMix (Roche, 07958935001). These amplicons were subsequently sent for long-read amplicon sequencing using Oxford Nanopore Technology at Genewiz (Azenta Life Sciences, USA).

Reads were aligned to the reference Trp53 sequence by minimap2, and variants were phased using WhatsHap v2.8^67^. Note that manually generated VCF files were used as input for Whatshap, containing only the Trp53 mutations called in our bulk exome sequencing analysis.

#### Barcode lineage tracing and analysis

CRISPR/Cas9 knockout of *Msh6* was performed in C57BL/6 mouse-derived prostate organoid cells by electroporation of Cas9/sgRNA ribonucleoprotein complex alongside a non-targeting control (Methods: CRISPR/Cas9 Gene Editing). These lines were cultured for 8 months to allow mutations to accumulate. The cells were then barcoded using an approach adapted from the ClonMapper system^68^, in which the barcoding plasmid backbone was substituted with CROP-Seq v2 vector (Addgene Plasmid #127458)^69^. As per the protocol, cells were infected with barcode-containing lentivirus at a low multiplicity of infection (MOI = 0.1) to ensure most cells incorporated only a single barcode. Barcoded cells were selected for with 5 µg/mL puromycin. After barcoding, cells were cultured for 26 passages to stabilize the barcode system. To facilitate tumor formation in vivo, *Trp53* was additionally knocked out using CRISPR/Cas9. Cells were injected into mice as indicated in Methods: In vivo organoid allografts.

Genomic DNA from the resulting tumors was isolated and prepared for sequencing using a 2-step PCR protocol to introduce sequencing adapters and unique dual indices, adapted from the ClonMapper system^68^ (Supplementary Table S8). Amplicon sequencing was performed on a NovaSeq X (UCSF CAT) with a target read depth of ∼10 million per sample. The limit of detection was imposed by input gDNA amount – 1µg used which corresponds to ∼150,000 diploid genomes or ∼0.001%. Analysis of amplicon sequencing was performed using PyCashier v23.1.2 with a count filter of 20 and default parameters^68^ ([GitHub](https://github.com/brocklab/pycashier)). The frequency of each barcode was then calculated as the fraction of total PyCashier-filtered reads corresponding to each unique barcode.

### Whole-exome sequencing and processing^30^

#### Sample collection and whole-exome sequencing

Murine samples were collected from tumors, pregrafts and SELs to investigate genomic evolution. Genomic DNA was isolated from cell pellets or tumor tissue using the Qiagen DNeasy Blood & Tissue Kit (Qiagen, 69504). Whole-exome sequencing (WES) was performed by MedGenome, utilizing the Agilent SureSelectXT Mouse All Exon kit for library preparation. Sequencing was carried out on an Illumina NovaSeq platform, producing 100 bp paired-end reads at the mean depth of 52X. MedGenome processed the raw sequencing data, including quality control, read alignment, and base recalibration, before delivering the processed BAM files to our team for further analysis. The mouse reference genome assembly GRCm38 was used for all genomic and bioinformatic analyses.

#### Variant calling and initial filtration

Following receipt of the BAM files, we performed both germline and somatic variant calling on each sample using the Strelka2 (v2.9) variant caller^70^ configured with default parameters for whole exome to detect single-nucleotide variants (SNVs) and indels (1-49 base pairs). Only variants designated as “PASS” were retained. For somatic variant calling, pre-CRISPR normal wild-type murine prostate cells were used as the matched normal sample. To eliminate potential stromal or host-specific variants from our tumor samples (excluding pregraft samples), we conducted an additional filtration step. Variants from the tumor samples were compared to whole-exome sequencing data from the host mouse’s tail tissue, which was processed through the same pipeline as the tumors and pregrafts. For SNVs, we excluded all tumor variants that matched exactly with those found in the host tail tissue. For indels, however, we recognized that slight positional discrepancies could occur due to alignment uncertainties inherent in indel detection^71–73^. Therefore, we excluded indels if they overlapped with indels in the host mouse within a 10-bp window, using bedtools version 2.31.0^74^. By considering a 10 bp overlap, we ensured that host-specific indels with slight positional variations were excluded, preventing them from being misclassified as tumor-specific mutations. At this stage, we did not apply any filtration based on variant allele frequency or known SNPs in order to maximize the pool of potential variants for the downstream analyses. Following these filtering steps, the final variant set consisted of 1,261,865 mutations, including 869,189 SNVs and 392,676 indels.

#### CRISPR-targeted gene exclusion

In all CRISPR-engineered samples, including pregrafts, tumors, and ex-vivo cultures, variants within CRISPR-targeted genes were excluded altogether from further analysis to prevent any bias introduced by pre-existing genetic modifications. For instance, in tumors characterized by *Pten*^KO^*;Msh2*^KO^ genotype, all residual variants within Pten and Msh2 were systematically removed.

#### Copy Number Alteration and Fraction Genome Altered analyses

Copy number alterations (CNA) were assessed using CNVkit version 0.9.10^75^. CNVkit with default parameters calculated log2 copy ratios, analyzing tumor and pregrafts samples referencing normal murine prostate tissue to detect regions of chromosomal gains and losses.

Moreover, to quantify genomic instability in our samples, we calculated the Fraction of Genome Altered (FGA) based on log2 ratios. Briefly, a diploid baseline was assumed, where a single-copy gain corresponds to a log2 ratio of approximately 0.585 and a single-copy loss of −1.0. However, due to tumor heterogeneity and the presence of stromal cells, these values were adjusted to avoid underestimating CNAs^76^. A conservative threshold of ±0.2 in log2 scale was used to account for sample purity and clonality, ensuring detection of lower-amplitude CNAs. Specifically, this threshold corresponds to a copy ratio of 1.14 for gains and 0.62 for losses, approximately 24% below theoretical values, compensating for normal cell admixture. FGA was then calculated as the fraction of the genome showing gains or losses beyond these thresholds, providing a measure of genomic instability. However, due to the low frequency of copy number alterations observed across the tumors, as demonstrated by the FGA versus TMB analysis, subsequent analyses were predominantly focused on SNVs and indels.

### Bulk RNA extraction and analysis

Cell pellets were collected, washed once with PBS, snap-frozen, and stored at −80°C until processing. Total RNA was isolated using the Qiagen RNeasy Plus Mini Kit (Qiagen, 74136) according to the manufacturer’s protocol. Briefly, frozen pellets were lysed on ice in 350 µL RLT buffer supplemented with 1% β-mercaptoethanol and homogenized using a 1 mL syringe fitted with a 20-gauge needle. RNA was purified and eluted twice with 50 µL nuclease-free water. RNA concentration and purity were assessed using a CLARIOstar LVis plate reader with CLARIOstar (software version 6.2). After confirmation, high-quality RNA preparations were submitted for sequencing. Library preparation and sequencing were performed at the UCSF Center for Advanced Technology (CAT), supported by UCSF PBBR, RRP IMIA, and NIH grant 1S10OD028511-01.

#### Preprocessing and Quantification

Raw paired-end sequences were processed through the following pipeline:

- Quality Control and Trimming: Reads were trimmed using Trim Galore (v0.6.10), which utilizes Cutadapt (v4.8). Parameters included a Phred score cutoff of 20, a maximum trimming error rate of 0.1, and a minimum adapter overlap of 3 base pairs (bp). Any read pairs resulting in sequences shorter than 20 bp were discarded.
- Transcript Quantification: Trimmed reads were quantified to generate length-scaled transcripts per million (TPM) utilizing Salmon (v1.10.3; quant mode, libType A). The mapping index was built from the Ensembl GRCm38 c57bl6j reference transcriptome (release 102) utilizing a dense sampling type, an auxiliary k-mer length of 31, and no decoys.
- Data Aggregation and Transformation: Per-sample abundance outputs were merged via pytximport (v0.11.0). The consolidated length-scaled TPM matrix was subsequently subjected to a variance-stabilizing transformation (VST) using pyDESeq2 (v0.5.0) for downstream analysis.

#### t-distributed Stochastic Neighbor Embedding

Dimensionality reduction via t-distributed Stochastic Neighbor Embedding (t-SNE) was performed on the length-scaled TPM matrix for pregrafts and *ex vivo*-cultured cell lines using the TSNE module from scikit-learn (v1.6.1) in Python (v3.12).

#### Differential Expression Analysis

Prior to the analysis, genes with fewer than 10 total read counts across all samples were filtered out. Subsequently, differential expression analysis between the AKTi-resistant and AKTi-sensitive groups was performed on the length-scaled TPM matrix utilizing pyDESeq2 (v0.5.0) with default parameters.

#### Gene Set Enrichment Analysis

Gene Set Enrichment Analysis (GSEA) was performed on the pyDESeq2 output using the decoupler package (v1.9.2). The MSigDB database^77^ was accessed via the get_resource function with the organism parameter set to mouse. Specifically, the WikiPathways collection was extracted and deduplicated by gene symbol. Genes were ranked for GSEA based on the stat column from the pyDESeq2 results. The analysis was conducted with 1,000 permutations, and gene sets comprising fewer than 5 genes were excluded from the evaluation.

### Patient data (public)

#### Clinical Data Acquisition

Clinical annotations and genomic alterations, encompassing mutations, copy-number alterations (CNAs), and structural variations, were obtained from cBioPortal-preprocessed data^63^. See the **Data availability** section for complete details on the dataset sources.

#### Definition of Treatment Exposure

In the MSK-CHORD prostate cancer cohort (*N* = 3,211; MSK Nature 2024^28^), ADT/ARPI and taxane exposure statuses were established using “Treatment per Sample (pre/post)” clinical parameters. Samples with a “Pre”-treatment status for all specified ADTs (abarelix, goserelin, degarelix, triptorelin, leuprolide, relugolix) and ARPIs (flutamide, bicalutamide, nilutamide, enzalutamide, apalutamide, darolutamide, abiraterone) were defined as ADT/ARPI non-exposed. Samples with a “Post”-treatment status for any of these agents were defined as ADT/ARPI exposed. This identical definition was applied to taxane exposure regarding the administration of paclitaxel, docetaxel, and cabazitaxel.

#### Genomic Alteration Classification

Samples from the MSK-CHORD (MSK Nature 2024^28^), MSK-IMPACT 50K Clinical Sequencing Cohort (MSK Cancer Cell 2026^35^), and Metastatic Prostate Adenocarcinoma (SU2C/PCF Dream Team, PNAS 2019^34^) cohorts were categorized by *PTEN* and *TP53* genomic alterations. Based on Onco Query Language (OQL), samples harboring “DRIVER” alterations in *PTEN* were defined as “*PTEN*-altered”, while those specifically presenting homozygous deletions (”HOMDEL”) were classified as “*PTEN*-deleted”. Samples without *PTEN* alterations were designated as “*PTEN*-intact”.

*TP53* loss-of-heterozygosity (LOH) was defined cohort-specifically. In the Metastatic Prostate Adenocarcinoma (SU2C/PCF Dream Team cohort^34^), *TP53* LOH was characterized by a “DRIVER” mutation accompanied by a heterozygous loss (”HETLOSS”) CNA. For the MSK-IMPACT 50K Clinical Sequencing cohort (MSK Cancer Cell 2026), *TP53* LOH was identified using allele-specific copy number (ASCN) inference from the FACETS algorithm^78^, defined as a “Partial loss” ASCN class occurring alongside a “DRIVER” mutation.

#### Survival Analysis

To evaluate clinical outcomes, samples were classified into four distinct groups based on concurrent ADT/ARPI exposure and *PTEN* status: “*PTEN*-intact, pre-ADT/ARPI”, “*PTEN*-intact, post-ADT/ARPI”, “*PTEN*-deleted, pre-ADT/ARPI”, and “*PTEN*-deleted, post-ADT/ARPI”. Overall survival (OS) differences across the groups were assessed via log-rank tests. Hazard ratios (HRs) and corresponding *P* values were calculated, with each *PTEN*-intact group serving as the control reference.

#### Co-alteration gene analysis in PTEN-altered prostate cancer

To identify genes co-altered with *PTEN*, genomic profiles were compared between the “*PTEN*-altered” and “*PTEN*-intact” groups. The alteration frequency for each gene was calculated as the proportion of samples in each group that harbored at least one genomic alteration. Enrichment of gene alterations was assessed by comparing alteration frequencies between the two groups. Statistical significance was evaluated using a two-sided Fisher’s exact test, with *P* values subsequently adjusted for multiple comparisons using the Benjamini-Hochberg (BH) method.

#### Quantification of TP53 Alteration Frequency Across PI3K Pathway Subgroups

To assess the relationship between PI3K pathway activation and TP53 alteration status in pan-cancer, a large cross-sectional patient cohort, MSK-IMPACT 50k^35^, was used. Tumor samples were stratified according to the presence or absence of genomic PI3K pathway driver alterations. Given that PI3K pathway activation could result from distinct genetic events across cancer types, tumors were designated as PI3K-altered if they harbored a driver alteration in *PTEN, PIK3CA, PIK3R1,* and/or *AKT1*. All remaining tumors were classified as PI3K-unaltered. TP53 alteration frequencies were subsequently quantified within each group across cancer types and used to evaluate the association between PI3K pathway activation and TP53 genomic alterations.

### Patient data (IPATential150^18^)

#### TP53 Mutation Annotation

IPATential150 (ClinicalTrials.gov NCT03072238) was previously described^18,19^. TP53 mutations in the IPATential150 dataset were identified using structural variant calls from Foundation Medicine (FMI) comprehensive genomic profiling of TP53 mutation class. Mutations were classified into three functional categories: dominant-negative, truncating/deletion (grouped and labeled as truncating), and missense, based on annotation from the NCI TP53 Database (Version R21^43^). Dominant-negative mutations were identified through the NCI database classification or manual curation of established hotspot variants (I254F and I254T). Truncating mutations were defined as nonsense, frameshift, or splice-site alterations according to the NCI database classification. TP53 deletion status was confirmed by copy number analysis of FMI data and was classified as truncating. Missense mutations were all other single amino acid substitutions. Patients without detected TP53 mutations were classified as No Mutation Detected (NMD). NMD was used as the reference group for analysis.

#### PI3K-WT vs. PI3K-Altered

PI3K-altered patients were defined as those with PTEN loss, AKT1 structural variants, or PIK3CA structural variants detected by genomic profiling. Patients without these alterations were classified as PI3K-WT (wild-type).

#### AKT Signature Scoring

Weighted AKT pathway activation scores were calculated from RNA-sequencing data using a 25-gene signature established by Shah, et al^47^. Genes were z-score normalized per gene across all samples. A weighted sum was calculated as the difference between the sum of up-regulated genes (weight > 0) and down-regulated genes (weight < 0). Pathway activity scores were computed as GSVA_up_ -GSVA_down_.

#### Kaplan-Meier and Cox Proportional Hazards Analysis

Radiographic progression-free survival (RPFS) was analyzed using Kaplan-Meier curves stratified by TP53 mutation status and treatment arm (Ipatasertib + Abiraterone vs. Placebo + Abiraterone). Hazard ratios (HRs) and 95% confidence intervals (CIs) were estimated using univariable Cox proportional hazards regression with NMD patients or Placebo treatment group as the reference category.

#### Statistical Analysis

Pairwise comparisons of AKT signature scores between biomarker subgroups were performed using Wilcoxon rank-sum tests. All p-values are two-sided, and p < 0.05 was considered statistically significant. Statistical analyses were performed in RStudio (Version 2024.12.1+563) using the survival, survminer, and ggplot2 packages.

#### Statistical analysis

GraphPad Prism 10 was used to determine statistical significance. Different statistical tests were used depending on the type of data. More details can be found in the figure captions.

## References

1. Jamaspishvili, T., Berman, D.M., Ross, A.E., Scher, H.I., De Marzo, A.M., Squire, J.A., and Lotan, T.L. (2018). Clinical implications of PTEN loss in prostate cancer. Nat. Rev. Urol. 15, 222–234. 10.1038/nrurol.2018.9.

2. Sircar, K., Yoshimoto, M., Monzon, F.A., Koumakpayi, I.H., Katz, R.L., Khanna, A., Alvarez, K., Chen, G., Darnel, A.D., Aprikian, A.G., et al. (2009). PTEN genomic deletion is associated with p-Akt and AR signalling in poorer outcome, hormone refractory prostate cancer. J. Pathol. 218, 505–513. 10.1002/path.2559.

3. Lotan, T.L., Gurel, B., Sutcliffe, S., Esopi, D., Liu, W., Xu, J., Hicks, J.L., Park, B.H., Humphreys, E., Partin, A.W., et al. (2011). PTEN protein loss by immunostaining: analytic validation and prognostic indicator for a high risk surgical cohort of prostate cancer patients. Clin. Cancer Res. 17, 6563–6573. 10.1158/1078-0432.CCR-11-1244.

4. Krohn, A., Diedler, T., Burkhardt, L., Mayer, P.-S., De Silva, C., Meyer-Kornblum, M., Kötschau, D., Tennstedt, P., Huang, J., Gerhäuser, C., et al. (2012). Genomic deletion of PTEN is associated with tumor progression and early PSA recurrence in ERG fusion-positive and fusion-negative prostate cancer. Am. J. Pathol. 181, 401–412. 10.1016/j.ajpath.2012.04.026.

5. Carver, B.S., Chapinski, C., Wongvipat, J., Hieronymus, H., Chen, Y., Chandarlapaty, S., Arora, V.K., Le, C., Koutcher, J., Scher, H., et al. (2011). Reciprocal feedback regulation of PI3K and androgen receptor signaling in PTEN-deficient prostate cancer. Cancer Cell 19, 575–586. 10.1016/j.ccr.2011.04.008.

6. He, Y., Sun, M.M., Zhang, G.G., Yang, J., Chen, K.S., Xu, W.W., and Li, B. (2021). Targeting PI3K/Akt signal transduction for cancer therapy. Signal Transduct. Target. Ther. 6, 425. 10.1038/s41392-021-00828-5.

7. Toren, P., Kim, S., Cordonnier, T., Crafter, C., Davies, B.R., Fazli, L., Gleave, M.E., and Zoubeidi, A. (2015). Combination AZD5363 with Enzalutamide Significantly Delays Enzalutamide-resistant Prostate Cancer in Preclinical Models. Eur. Urol. 67, 986–990. 10.1016/j.eururo.2014.08.006.

8. Thomas, C., Lamoureux, F., Crafter, C., Davies, B.R., Beraldi, E., Fazli, L., Kim, S., Thaper, D., Gleave, M.E., and Zoubeidi, A. (2013). Synergistic targeting of PI3K/AKT pathway and androgen receptor axis significantly delays castration-resistant prostate cancer progression in vivo. Mol. Cancer Ther. 12, 2342–2355. 10.1158/1535-7163.MCT-13-0032.

9. Sugawara, T., Nevedomskaya, E., Heller, S., Böhme, A., Lesche, R., von Ahsen, O., Grünewald, S., Nguyen, H.M., Corey, E., Baumgart, S.J., et al. (2024). Dual targeting of the androgen receptor and PI3K/AKT/mTOR pathways in prostate cancer models improves antitumor efficacy and promotes cell apoptosis. Mol. Oncol. 18, 726–742. 10.1002/1878-0261.13577.

10. Qi, W., Morales, C., Cooke, L.S., Johnson, B., Somer, B., and Mahadevan, D. (2015). Reciprocal feedback inhibition of the androgen receptor and PI3K as a novel therapy for castrate-sensitive and -resistant prostate cancer. Oncotarget 6, 41976–41987. 10.18632/oncotarget.5659.

11. Toren, P., Kim, S., Johnson, F., and Zoubeidi, A. (2016). Combined AKT and MEK Pathway Blockade in Pre-Clinical Models of Enzalutamide-Resistant Prostate Cancer. PLoS ONE 11, e0152861. 10.1371/journal.pone.0152861.

12. De Velasco, M.A., Kura, Y., Yoshikawa, K., Nishio, K., Davies, B.R., and Uemura, H. (2016). Efficacy of targeted AKT inhibition in genetically engineered mouse models of PTEN-deficient prostate cancer. Oncotarget 7, 15959–15976. 10.18632/oncotarget.7557.

13. Mao, N., Zhang, Z., Lee, Y.S., Choi, D., Rivera, A.A., Li, D., Lee, C., Haywood, S., Chen, X., Chang, Q., et al. (2021). Defining the therapeutic selective dependencies for distinct subtypes of PI3K pathway-altered prostate cancers. Nat. Commun. 12, 5053. 10.1038/s41467-021-25341-9.

14. Adelaiye-Ogala, R., Gryder, B.E., Nguyen, Y.T.M., Alilin, A.N., Grayson, A.R., Bajwa, W., Jansson, K.H., Beshiri, M.L., Agarwal, S., Rodriguez-Nieves, J.A., et al. (2020). Targeting the PI3K/AKT pathway overcomes enzalutamide resistance by inhibiting induction of the glucocorticoid receptor. Mol. Cancer Ther. 19, 1436–1447. 10.1158/1535-7163.MCT-19-0936.

15. Fizazi, K., George, D.J., De Santis, M., Clarke, N., Fay, A.P., Uemura, H., Grinsted, L., Rooney, C., Verheijen, R.B., Anjum, R., et al. (2021). A phase III trial of capivasertib and abiraterone versus placebo and abiraterone in patients with *de novo* metastatic hormone-sensitive prostate cancer characterized by PTEN deficiency (CAPItello-281). JCO 39, TPS178–TPS178. 10.1200/JCO.2021.39.6_suppl.TPS178.

16. Rescigno, P., Porta, N., Finneran, L., Riisnaes, R., Figueiredo, I., Carreira, S., Flohr, P., Miranda, S., Bertan, C., Ferreira, A., et al. (2024). Capivasertib in combination with enzalutamide for metastatic castration resistant prostate cancer after docetaxel and abiraterone: Results from the randomized phase II RE-AKT trial. Eur. J. Cancer 205, 114103. 10.1016/j.ejca.2024.114103.

17. de Bono, J.S., De Giorgi, U., Rodrigues, D.N., Massard, C., Bracarda, S., Font, A., Arranz Arija, J.A., Shih, K.C., Radavoi, G.D., Xu, N., et al. (2019). Randomized Phase II Study Evaluating Akt Blockade with Ipatasertib, in Combination with Abiraterone, in Patients with Metastatic Prostate Cancer with and without PTEN Loss. Clin. Cancer Res. 25, 928–936. 10.1158/1078-0432.CCR-18-0981.

18. Sweeney, C., Bracarda, S., Sternberg, C.N., Chi, K.N., Olmos, D., Sandhu, S., Massard, C., Matsubara, N., Alekseev, B., Parnis, F., et al. (2021). Ipatasertib plus abiraterone and prednisolone in metastatic castration-resistant prostate cancer (IPATential150): a multicentre, randomised, double-blind, phase 3 trial. Lancet 398, 131–142. 10.1016/S0140-6736(21)00580-8.

19. de Bono, J.S., He, M., Shi, Z., Nowicka, M., Bracarda, S., Sternberg, C.N., Chi, K.N., Olmos, D., Sandhu, S., Massard, C., et al. (2025). Final Overall Survival and Molecular Data Associated with Clinical Outcomes in Patients Receiving Ipatasertib and Abiraterone in the Phase 3 IPATential150 Trial. Eur. Urol. 87, 672–682. 10.1016/j.eururo.2024.12.015.

20. Fizazi, K., Clarke, N.W., De Santis, M., Uemura, H., Fay, A.P., Karadurmus, N., Kwiatkowski, M., Alvarez-Fernandez, C., Jiang, S., Sotelo, M., et al. (2026). Capivasertib plus abiraterone in PTEN-deficient metastatic hormone-sensitive prostate cancer: CAPItello-281 phase III study. Ann. Oncol. 37, 53–68. 10.1016/j.annonc.2025.10.004.

21. Werneck Gomes, H., Lister, N.L., Keerthikumar, S., Niranjan, B., Richards, M.G., Ryan, A., Kwan, E.M., Risbridger, G.P., and Taylor, R.A. (2025). p-AKT Protein Expression Predicts Response to AKT Inhibitor Combined with Docetaxel Therapy in Adenocarcinoma and Neuroendocrine Prostate Cancer. Clin. Cancer Res. 31, 2727–2740. 10.1158/1078-0432.CCR-24-3848.

22. Chen, Z., Trotman, L.C., Shaffer, D., Lin, H.-K., Dotan, Z.A., Niki, M., Koutcher, J.A., Scher, H.I., Ludwig, T., Gerald, W., et al. (2005). Crucial role of p53-dependent cellular senescence in suppression of Pten-deficient tumorigenesis. Nature 436, 725–730. 10.1038/nature03918.

23. Quigley, D.A., Dang, H.X., Zhao, S.G., Lloyd, P., Aggarwal, R., Alumkal, J.J., Foye, A., Kothari, V., Perry, M.D., Bailey, A.M., et al. (2018). Genomic hallmarks and structural variation in metastatic prostate cancer. Cell 174, 758–769.e9. 10.1016/j.cell.2018.06.039.

24. Li, J., Yen, C., Liaw, D., Podsypanina, K., Bose, S., Wang, S.I., Puc, J., Miliaresis, C., Rodgers, L., McCombie, R., et al. (1997). PTEN, a putative protein tyrosine phosphatase gene mutated in human brain, breast, and prostate cancer. Science 275, 1943–1947. 10.1126/science.275.5308.1943.

25. Horoszewicz, J.S., Leong, S.S., Chu, T.M., Wajsman, Z.L., Friedman, M., Papsidero, L., Kim, U., Chai, L.S., Kakati, S., Arya, S.K., et al. (1980). The LNCaP cell line--a new model for studies on human prostatic carcinoma. Prog. Clin. Biol. Res. 37, 115–132.

26. Chappell, W.H., Lehmann, B.D., Terrian, D.M., Abrams, S.L., Steelman, L.S., and McCubrey, J.A. (2012). p53 expression controls prostate cancer sensitivity to chemotherapy and the MDM2 inhibitor Nutlin-3. Cell Cycle 11, 4579–4588. 10.4161/cc.22852.

27. Barretina, J., Caponigro, G., Stransky, N., Venkatesan, K., Margolin, A.A., Kim, S., Wilson, C.J., Lehár, J., Kryukov, G.V., Sonkin, D., et al. (2012). The Cancer Cell Line Encyclopedia enables predictive modelling of anticancer drug sensitivity. Nature 483, 603–607. 10.1038/nature11003.

28. Jee, J., Fong, C., Pichotta, K., Tran, T.N., Luthra, A., Waters, M., Fu, C., Altoe, M., Liu, S.-Y., Maron, S.B., et al. (2024). Automated real-world data integration improves cancer outcome prediction. Nature 636, 728–736. 10.1038/s41586-024-08167-5.

29. Abida, W., Armenia, J., Gopalan, A., Brennan, R., Walsh, M., Barron, D., Danila, D., Rathkopf, D., Morris, M., Slovin, S., et al. (2017). Prospective genomic profiling of prostate cancer across disease states reveals germline and somatic alterations that may affect clinical decision making. JCO Precis. Oncol. 2017. 10.1200/PO.17.00029.

30. Moussavi-Baygi, R., Ryan, M.J., Sim, W., Hoelscher, S.B., Luga, V., Chandrakumar, A.A., Hoes, L., Cha, J., Lee, Y.S., Herm, K., et al. (2025). Stochastically Emergent Tumors offer in vivo whole genome interrogation of cancer evolution from non-malignant precursors. BioRxiv. 10.1101/2025.03.17.643814.

31. Taylor, B.S., Schultz, N., Hieronymus, H., Gopalan, A., Xiao, Y., Carver, B.S., Arora, V.K., Kaushik, P., Cerami, E., Reva, B., et al. (2010). Integrative genomic profiling of human prostate cancer. Cancer Cell 18, 11–22. 10.1016/j.ccr.2010.05.026.

32. Gencel-Augusto, J., and Lozano, G. (2020). p53 tetramerization: at the center of the dominant-negative effect of mutant p53. Genes Dev. 34, 1128–1146. 10.1101/gad.340976.120.

33. Zhang, Y., Kwok-Shing Ng, P., Kucherlapati, M., Chen, F., Liu, Y., Tsang, Y.H., de Velasco, G., Jeong, K.J., Akbani, R., Hadjipanayis, A., et al. (2017). A Pan-Cancer Proteogenomic Atlas of PI3K/AKT/mTOR Pathway Alterations. Cancer Cell 31, 820–832.e3. 10.1016/j.ccell.2017.04.013.

34. Abida, W., Cyrta, J., Heller, G., Prandi, D., Armenia, J., Coleman, I., Cieslik, M., Benelli, M., Robinson, D., Van Allen, E.M., et al. (2019). Genomic correlates of clinical outcome in advanced prostate cancer. Proc Natl Acad Sci USA 116, 11428–11436. 10.1073/pnas.1902651116.

35. Bandlamudi, C., Muldoon, D., de Bruijn, I., Zhang, M., Gormally, M.V., Harrold, E.C., Nandakumar, S., Smith, S.A., Jeng, M.Y., Woods, S., et al. (2026). Cancer type-specific variation in patterns of driver alterations across 50,000 tumors. Cancer Cell 44, 1045–1062.e6. 10.1016/j.ccell.2026.03.003.

36. Watson, P.A., Arora, V.K., and Sawyers, C.L. (2015). Emerging mechanisms of resistance to androgen receptor inhibitors in prostate cancer. Nat. Rev. Cancer 15, 701–711. 10.1038/nrc4016.

37. Gris-Oliver, A., Palafox, M., Monserrat, L., Brasó-Maristany, F., Òdena, A., Sánchez-Guixé, M., Ibrahim, Y.H., Villacampa, G., Grueso, J., Parés, M., et al. (2020). Genetic Alterations in the PI3K/AKT Pathway and Baseline AKT Activity Define AKT Inhibitor Sensitivity in Breast Cancer Patient-derived Xenografts. Clin. Cancer Res. 26, 3720–3731. 10.1158/1078-0432.CCR-19-3324.

38. Cai, Y., Xu, G., Wu, F., Michelini, F., Chan, C., Qu, X., Selenica, P., Ladewig, E., Castel, P., Cheng, Y., et al. (2021). Genomic Alterations in PIK3CA-Mutated Breast Cancer Result in mTORC1 Activation and Limit the Sensitivity to PI3Kα Inhibitors. Cancer Res. 81, 2470–2480. 10.1158/0008-5472.CAN-20-3232.

39. Mao, N., Lee, Y.S., Salsabeel, N., Zhang, Z., Li, D., Kaur, H., Chen, X., Chang, Q., Mehta, S., Barnes, J., et al. (2025). Uncoupling of Akt and mTOR signaling drives resistance to Akt inhibition in PTEN loss prostate cancers. Sci. Adv. 11, eadq3802. 10.1126/sciadv.adq3802.

40. Chiang, Y.-T., Chien, Y.-C., Lin, Y.-H., Wu, H.-H., Lee, D.-F., and Yu, Y.-L. (2021). The Function of the Mutant p53-R175H in Cancer. Cancers (Basel) 13. 10.3390/cancers13164088.

41. Natan, E., Hirschberg, D., Morgner, N., Robinson, C.V., and Fersht, A.R. (2009). Ultraslow oligomerization equilibria of p53 and its implications. Proc Natl Acad Sci USA 106, 14327–14332. 10.1073/pnas.0907840106.

42. Petitjean, A., Mathe, E., Kato, S., Ishioka, C., Tavtigian, S.V., Hainaut, P., and Olivier, M. (2007). Impact of mutant p53 functional properties on TP53 mutation patterns and tumor phenotype: lessons from recent developments in the IARC TP53 database. Hum. Mutat. 28, 622–629. 10.1002/humu.20495.

43. The TP53 Database https://tp53.cancer.gov/.

44. Giacomelli, A.O., Yang, X., Lintner, R.E., McFarland, J.M., Duby, M., Kim, J., Howard, T.P., Takeda, D.Y., Ly, S.H., Kim, E., et al. (2018). Mutational processes shape the landscape of TP53 mutations in human cancer. Nat. Genet. 50, 1381–1387. 10.1038/s41588-018-0204-y.

45. Freed-Pastor, W.A., and Prives, C. (2012). Mutant p53: one name, many proteins. Genes Dev. 26, 1268–1286. 10.1101/gad.190678.112.

46. Terzian, T., Suh, Y.-A., Iwakuma, T., Post, S.M., Neumann, M., Lang, G.A., Van Pelt, C.S., and Lozano, G. (2008). The inherent instability of mutant p53 is alleviated by Mdm2 or p16INK4a loss. Genes Dev. 22, 1337–1344. 10.1101/gad.1662908.

47. Shah, K., Secrest, M.H., Zhou, W., Wang, S., Canter, D., Zhang, Y., Jin, D., Sokol, E., Nowicka, M., Ang Houle, A., et al. (2025). Clinical Context Shapes the Relationship between Genomic Alterations and Response to AR Inhibitors and Chemotherapy in Metastatic Prostate Cancer. Clin. Cancer Res. 31, 2824–2838. 10.1158/1078-0432.CCR-24-1812.

48. Chen, M., Choi, S., Wen, T., Chen, C., Thapa, N., Lee, J.H., Cryns, V.L., and Anderson, R.A. (2022). A p53-phosphoinositide signalosome regulates nuclear AKT activation. Nat. Cell Biol. 24, 1099–1113. 10.1038/s41556-022-00949-1.

49. McCourt, C.K., Gross, J., Kalinsky, K., Guan, P., McShane, L.M., Wang, V., O’Dwyer, P.J., Lahey, M.T., Maican, C., Bu, X., et al. (2025). Comprehensive Molecular and Genomic Analysis of NCI-MATCH Subprotocol Y: Capivasertib in Patients With an AKT1 E17K-Mutated Tumor. JCO Precis. Oncol. 9, e2400614. 10.1200/PO-24-00614.

50. Tang, Q., Su, Z., Gu, W., and Rustgi, A.K. (2020). Mutant p53 on the path to metastasis. Trends Cancer 6, 62–73. 10.1016/j.trecan.2019.11.004.

51. Dittmer, D., Pati, S., Zambetti, G., Chu, S., Teresky, A.K., Moore, M., Finlay, C., and Levine, A.J. (1993). Gain of function mutations in p53. Nat. Genet. 4, 42–46. 10.1038/ng0593-42.

52. Yue, X., Zhao, Y., Xu, Y., Zheng, M., Feng, Z., and Hu, W. (2017). Mutant p53 in Cancer: Accumulation, Gain-of-Function, and Therapy. J. Mol. Biol. 429, 1595–1606. 10.1016/j.jmb.2017.03.030.

53. Donehower, L.A., Soussi, T., Korkut, A., Liu, Y., Schultz, A., Cardenas, M., Li, X., Babur, O., Hsu, T.-K., Lichtarge, O., et al. (2019). Integrated analysis of TP53 gene and pathway alterations in the cancer genome atlas. Cell Rep. 28, 1370–1384.e5. 10.1016/j.celrep.2019.07.001.

54. Ho, T.L.F., Lee, M.Y., Goh, H.C., Ng, G.Y.N., Lee, J.J.H., Kannan, S., Lim, Y.T., Zhao, T., Lim, E.K.H., Phua, C.Z.J., et al. (2023). Domain-specific p53 mutants activate EGFR by distinct mechanisms exposing tissue-independent therapeutic vulnerabilities. Nat. Commun. 14, 1726. 10.1038/s41467-023-37223-3.

55. Chan, I.C.C., Zhang, P., Pan, X., Castro, C., Fox, N., Lewis, A.M., Weis, K., Cuibus, A., Tittley, S., Petrone, G., et al. (2026). CDK4/6 inhibition mitigates chemotherapy-induced expansion of TP53-mutant clonal hematopoiesis. Nat. Genet. 58, 582–592. 10.1038/s41588-026-02526-w.

56. George, J., Maas, L., Abedpour, N., Cartolano, M., Kaiser, L., Fischer, R.N., Scheel, A.H., Weber, J.-P., Hellmich, M., Bosco, G., et al. (2024). Evolutionary trajectories of small cell lung cancer under therapy. Nature 627, 880–889. 10.1038/s41586-024-07177-7.

57. Zhang, X., Hao, Q., Yang, W., Yu, Y., Yan, Q., Wu, Z., Hu, Z., Zhou, X., and Wang, J. (2026). Mutant p53 sensitizes KRAS-driven lung adenocarcinoma to immunotherapy by repressing SPP1. Sci. Adv. 12, eaeg9953. 10.1126/sciadv.aeg9953.

58. Morton, J.P., Timpson, P., Karim, S.A., Ridgway, R.A., Athineos, D., Doyle, B., Jamieson, N.B., Oien, K.A., Lowy, A.M., Brunton, V.G., et al. (2010). Mutant p53 drives metastasis and overcomes growth arrest/senescence in pancreatic cancer. Proc Natl Acad Sci USA 107, 246–251. 10.1073/pnas.0908428107.

59. Muller, P.A.J., Caswell, P.T., Doyle, B., Iwanicki, M.P., Tan, E.H., Karim, S., Lukashchuk, N., Gillespie, D.A., Ludwig, R.L., Gosselin, P., et al. (2009). Mutant p53 drives invasion by promoting integrin recycling. Cell 139, 1327–1341. 10.1016/j.cell.2009.11.026.

60. Basu, S., Gnanapradeepan, K., Barnoud, T., Kung, C.-P., Tavecchio, M., Scott, J., Watters, A., Chen, Q., Kossenkov, A.V., and Murphy, M.E. (2018). Mutant p53 controls tumor metabolism and metastasis by regulating PGC-1α. Genes Dev. 32, 230–243. 10.1101/gad.309062.117.

61. Olive, K.P., Tuveson, D.A., Ruhe, Z.C., Yin, B., Willis, N.A., Bronson, R.T., Crowley, D., and Jacks, T. (2004). Mutant p53 gain of function in two mouse models of Li-Fraumeni syndrome. Cell 119, 847–860. 10.1016/j.cell.2004.11.004.

62. Zhu, J., Sammons, M.A., Donahue, G., Dou, Z., Vedadi, M., Getlik, M., Barsyte-Lovejoy, D., Al-awar, R., Katona, B.W., Shilatifard, A., et al. (2015). Gain-of-function p53 mutants co-opt chromatin pathways to drive cancer growth. Nature 525, 206–211. 10.1038/nature15251.

63. Cerami, E., Gao, J., Dogrusoz, U., Gross, B.E., Sumer, S.O., Aksoy, B.A., Jacobsen, A., Byrne, C.J., Heuer, M.L., Larsson, E., et al. (2012). The cBio cancer genomics portal: an open platform for exploring multidimensional cancer genomics data. Cancer Discov. 2, 401–404. 10.1158/2159-8290.CD-12-0095.

64. Platt, R.J., Chen, S., Zhou, Y., Yim, M.J., Swiech, L., Kempton, H.R., Dahlman, J.E., Parnas, O., Eisenhaure, T.M., Jovanovic, M., et al. (2014). CRISPR-Cas9 knockin mice for genome editing and cancer modeling. Cell 159, 440–455. 10.1016/j.cell.2014.09.014.

65. Bliss, C.I. (1939). The toxicity of poisons applied jointly. Ann. Applied Biology 26, 585–615. 10.1111/j.1744-7348.1939.tb06990.x.

66. Narimatsu, M., Bose, R., Pye, M., Zhang, L., Miller, B., Ching, P., Sakuma, R., Luga, V., Roncari, L., Attisano, L., et al. (2009). Regulation of planar cell polarity by Smurf ubiquitin ligases. Cell 137, 295–307. 10.1016/j.cell.2009.02.025.

67. Martin, M., Patterson, M., Garg, S., Fischer, S.O., Pisanti, N., Klau, G.W., Schöenhuth, A., and Marschall, T. (2016). WhatsHap: fast and accurate read-based phasing. bioRxiv.

68. Gutierrez, C., Al’Khafaji, A.M., Brenner, E., Johnson, K.E., Gohil, S.H., Lin, Z., Knisbacher, B.A., Durrett, R.E., Li, S., Parvin, S., et al. (2021). Multifunctional barcoding with ClonMapper enables high-resolution study of clonal dynamics during tumor evolution and treatment. Nat. Cancer 2, 758–772. 10.1038/s43018-021-00222-8.

69. Feldman, D., Singh, A., Schmid-Burgk, J.L., Carlson, R.J., Mezger, A., Garrity, A.J., Zhang, F., and Blainey, P.C. (2019). Optical pooled screens in human cells. Cell 179, 787–799.e17. 10.1016/j.cell.2019.09.016.

70. Kim, S., Scheffler, K., Halpern, A.L., Bekritsky, M.A., Noh, E., Källberg, M., Chen, X., Kim, Y., Beyter, D., Krusche, P., et al. (2018). Strelka2: fast and accurate calling of germline and somatic variants. Nat. Methods 15, 591–594. 10.1038/s41592-018-0051-x.

71. Narzisi, G., and Schatz, M.C. (2015). The challenge of small-scale repeats for indel discovery. Front. Bioeng. Biotechnol. 3, 8. 10.3389/fbioe.2015.00008.

72. Albers, C.A., Lunter, G., MacArthur, D.G., McVean, G., Ouwehand, W.H., and Durbin, R. (2011). Dindel: accurate indel calls from short-read data. Genome Res. 21, 961–973. 10.1101/gr.112326.110.

73. Li, H. (2014). Toward better understanding of artifacts in variant calling from high-coverage samples. Bioinformatics 30, 2843–2851. 10.1093/bioinformatics/btu356.

74. Quinlan, A.R., and Hall, I.M. (2010). BEDTools: a flexible suite of utilities for comparing genomic features. Bioinformatics 26, 841–842. 10.1093/bioinformatics/btq033.

75. Talevich, E., Shain, A.H., Botton, T., and Bastian, B.C. (2016). CNVkit: Genome-Wide Copy Number Detection and Visualization from Targeted DNA Sequencing. PLoS Comput. Biol. 12, e1004873. 10.1371/journal.pcbi.1004873.

76. Mermel, C.H., Schumacher, S.E., Hill, B., Meyerson, M.L., Beroukhim, R., and Getz, G. (2011). GISTIC2.0 facilitates sensitive and confident localization of the targets of focal somatic copy-number alteration in human cancers. Genome Biol. 12, R41. 10.1186/gb-2011-12-4-r41.

77. Liberzon, A., Birger, C., Thorvaldsdóttir, H., Ghandi, M., Mesirov, J.P., and Tamayo, P. (2015). The Molecular Signatures Database (MSigDB) hallmark gene set collection. Cell Syst. 1, 417–425. 10.1016/j.cels.2015.12.004.

78. Shen, R., and Seshan, V.E. (2016). FACETS: allele-specific copy number and clonal heterogeneity analysis tool for high-throughput DNA sequencing. Nucleic Acids Res. 44, e131. 10.1093/nar/gkw520.

