## Supplementary Figures for "*TP53* Mutation Class Predicts AKT Inhibitor Response in *PTEN*-Altered Prostate Cancer"

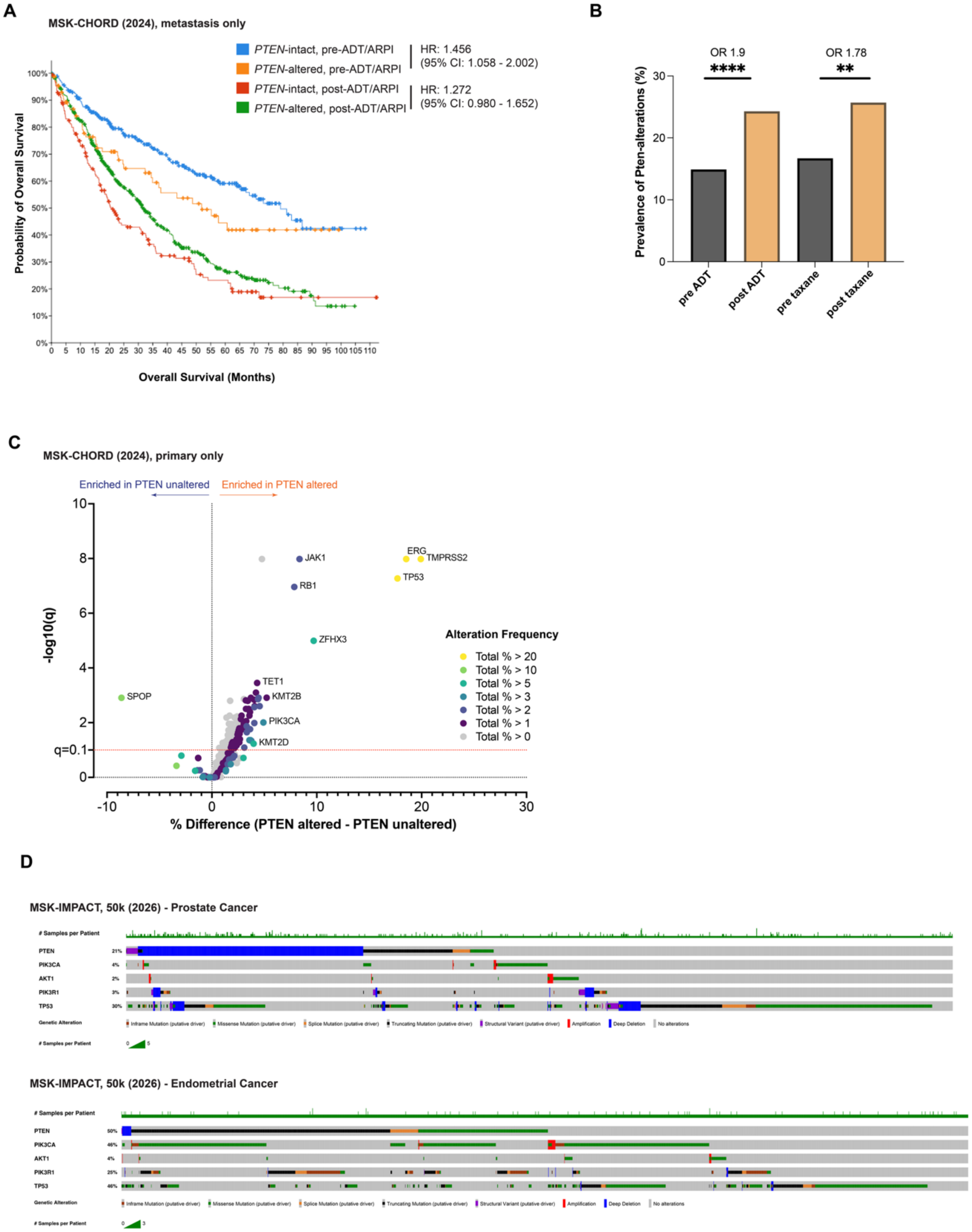



**Figure S1: Clinical and genomic features of *PTEN*-altered prostate cancer. A.** Kaplan-Meier overall survival of metastatic prostate cancer patients (MSK-CHORD) stratified by *PTEN* alteration status and exposure to AR-targeting therapies (ADT and/or ARPI). Hazard ratios were determined using the univariate Cox proportional hazards model. **B.** Prevalence of *PTEN*

deficiency in prostate cancer patients (MSK-CHORD, N = 3,211) stratified by treatment history. Statistical differences between groups were assessed using the Chi-square test for contingency tables. **C.** Comparison of alteration frequencies of genes enriched in *PTEN*-altered prostate cancer (MSK-CHORD, N = 287) relative to *PTEN*-intact (MSK-CHORD, N = 1,843) or vice-versa. The percent difference in alteration frequency was quantified, and significance was assessed by a two-sided Fisher’s exact test with Benjamini-Hochberg correction. Dot color represents the absolute frequency at which each gene is altered in the total cohort. **D.** Oncoprints supporting Figure 1D.

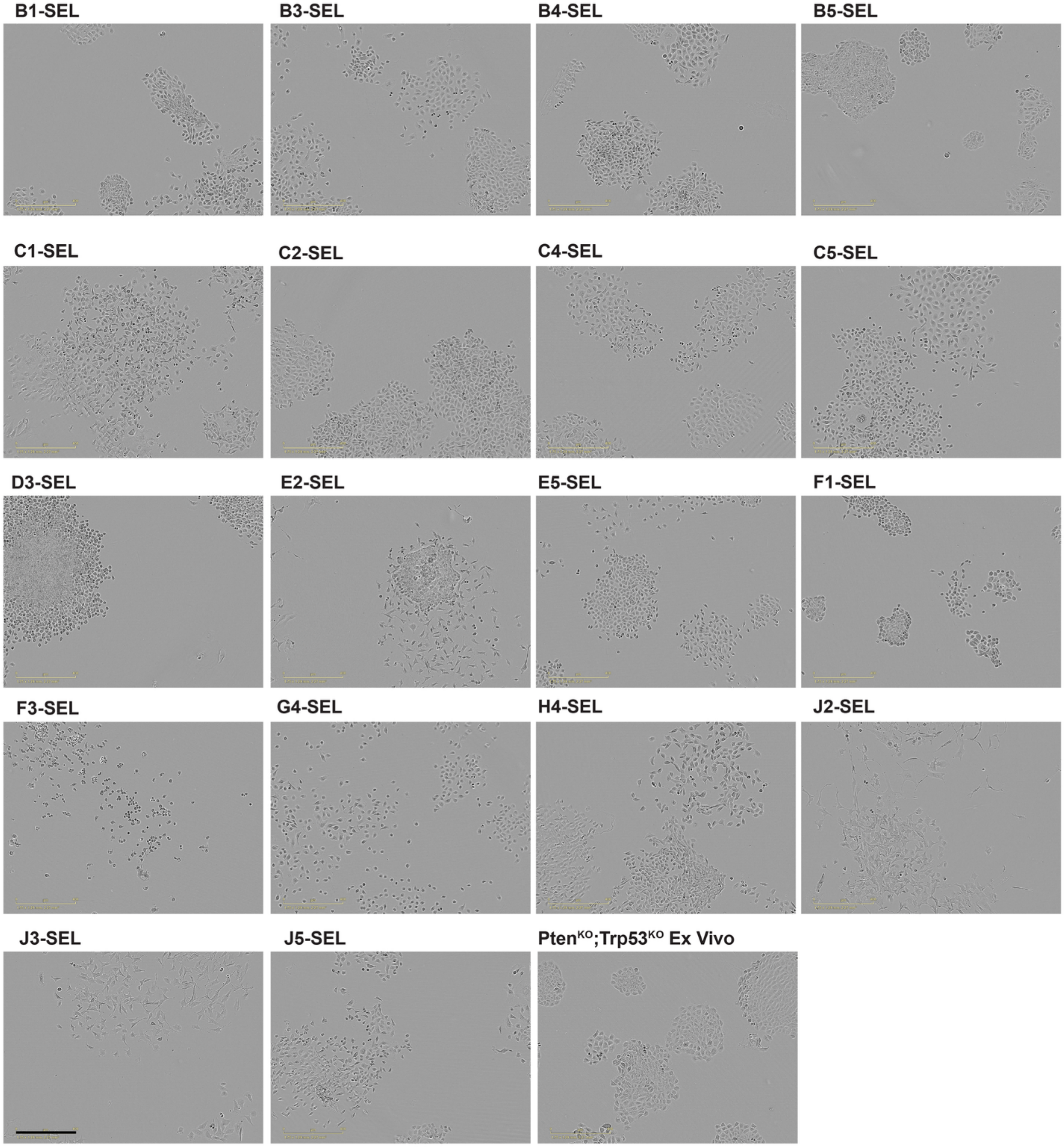


**Figure S2: Ex vivo SEL populations presented with diverse cellular morphologies**. Representative brightfield images (IncuCyte S3) depicting variable cell morphology in all different SELs. Scale bars: 400 µm. Data supporting Figure 2C.

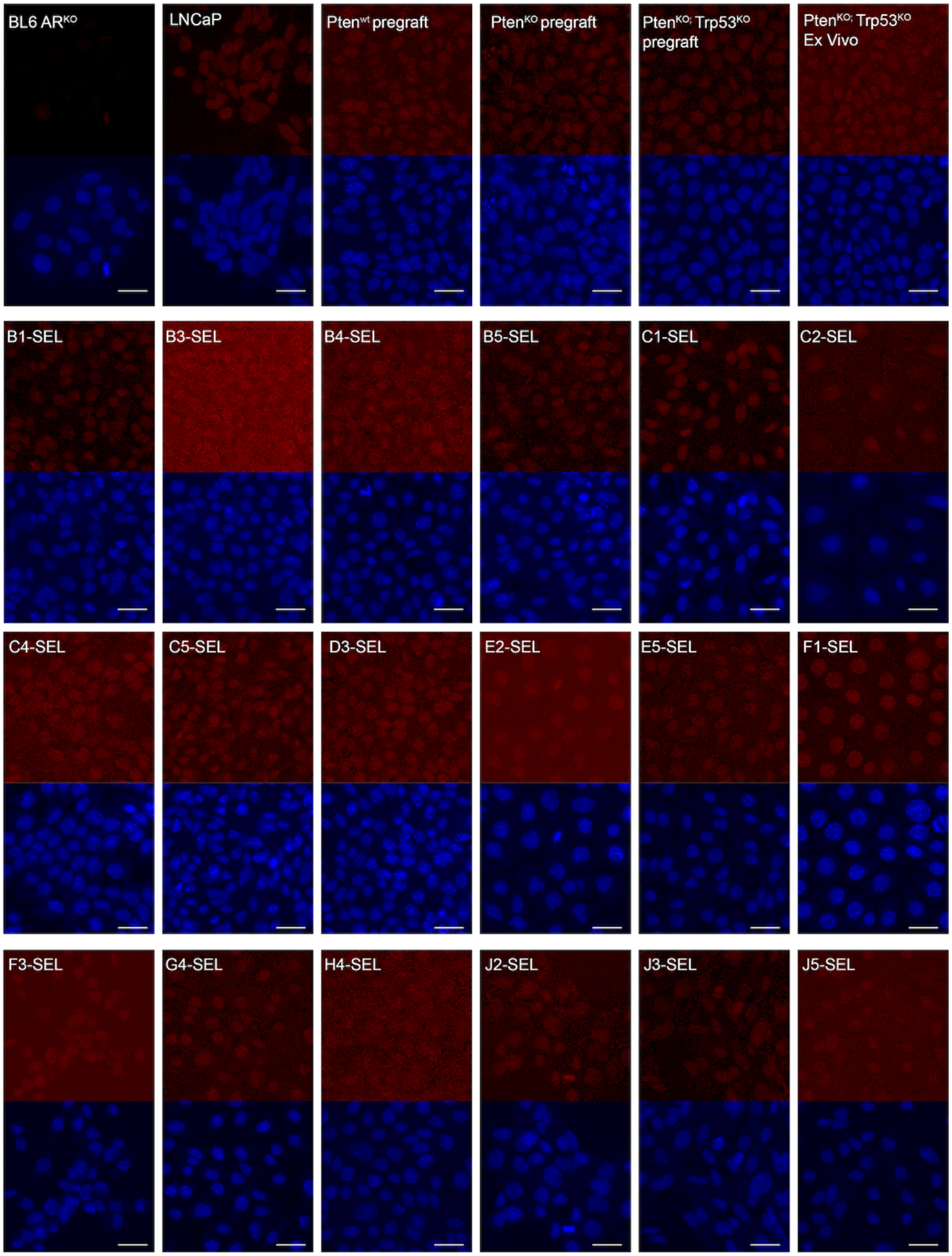



**Figure S3: Ex vivo SEL populations presented with variable nuclear androgen receptor signals.** Representative confocal images of AR immunofluorescence in different SELs. Nuclei were counterstained with DAPI (blue). Scale bars: 30 μm. Data supporting Figure 2D.

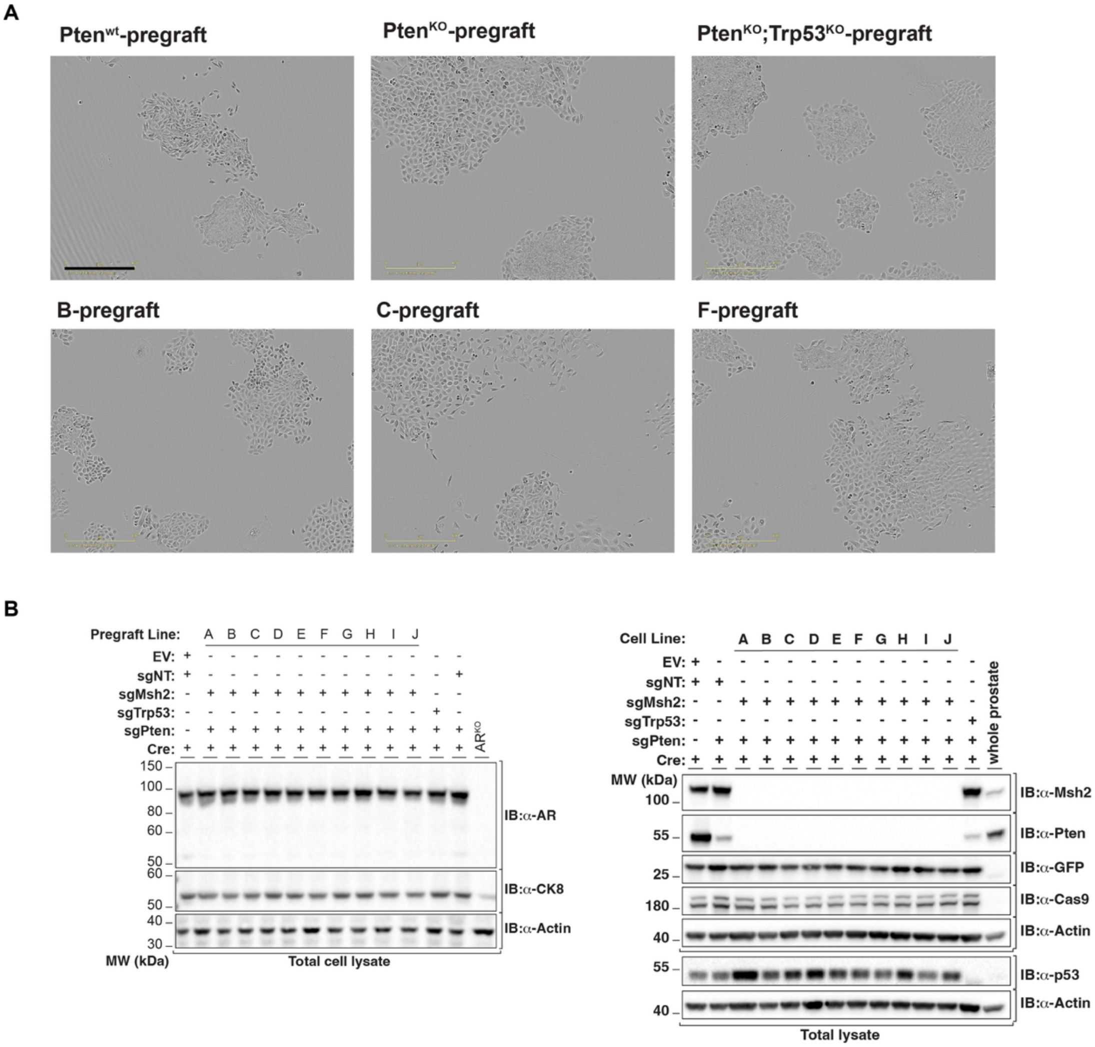


**Figure S4: Pregraft populations presented with uniform cellular characteristics. A.** Representative brightfield images (IncuCyte S3) depicting homogeneous cell morphology in different pregraft cell lines. Scale bars: 400 µm. **B.** Immunoblots showing comparison of AR, CK8 (left), Msh2, Pten, GFP, Cas9, and Trp53 (right) of total cell lysates from all A-J $Pten^{KO};Msh2^{KO}$ pregraft lines and one $Pten^{KO};Trp53^{KO}$ pregraft, prior to murine injection. Whole murine prostate lysate is shown as a reference. Data supporting Figure 2G.

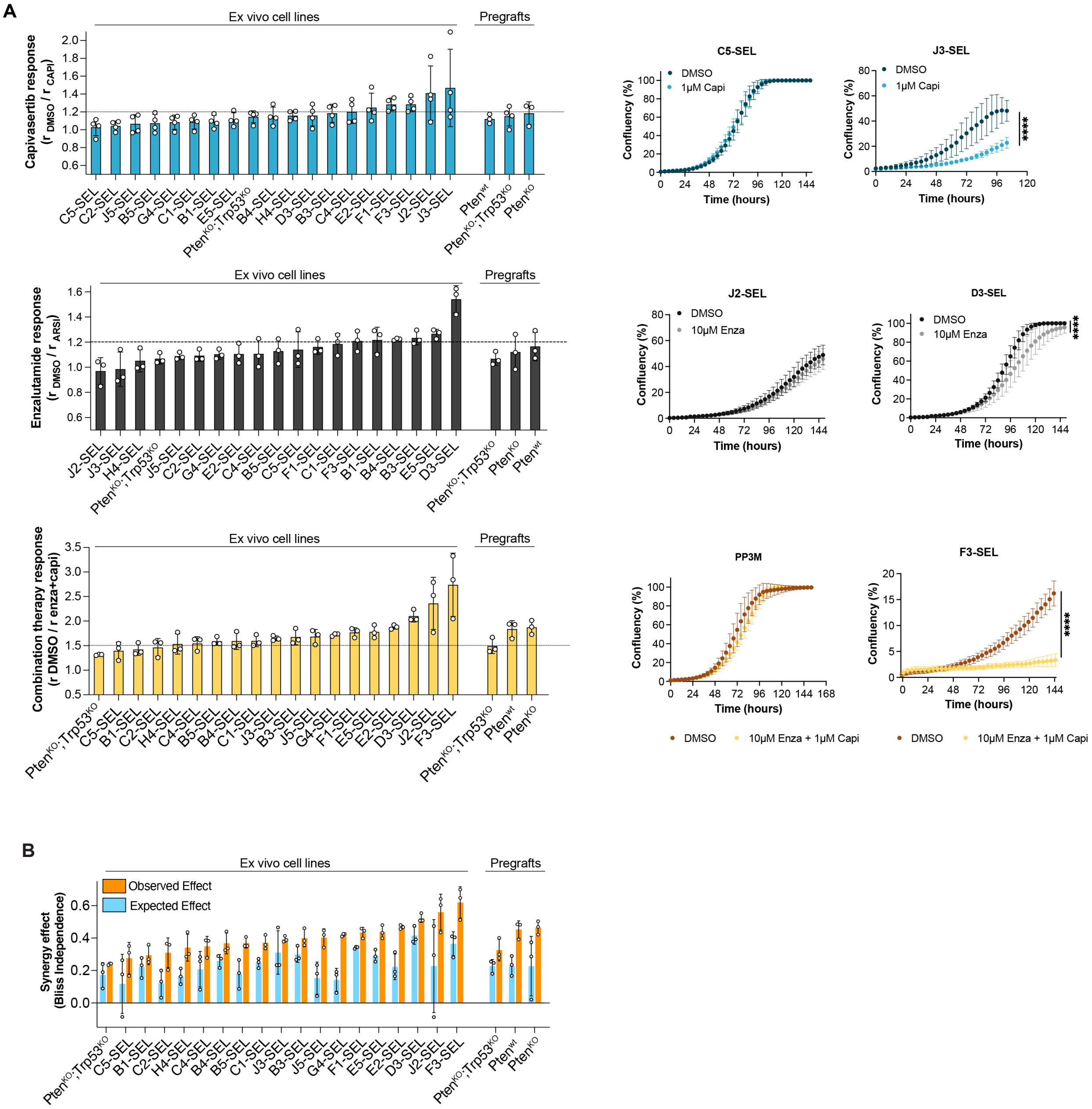



**Figure S5**: **Drug sensitivities of SELs to single or combined treatment with AKTi (capivasertib) and ARPI (enzalutamide). A**. SELs were treated with 1 µM capivasertib (AKTi, top), 10 µM enzalutamide (ARPI, middle), or a combination of both (bottom). Live-cell imaging using an IncuCyte S3 was performed to follow up growth kinetics. The exponential growth rate (r) in each condition was quantified by modeling a logistic growth curve on the data. Inhibition of growth speed was used as a readout of drug sensitivity. Statistical details are provided in Tables S6 and S7. Differences between logistic growth curves ($N_0$, r) were determined by the Extra sum-of-squares F test. **B.** The synergistic effect of AKTi and ARPI treatment was assessed using the Bliss Independence Model. An observed effect larger than the expected effect is indicative of synergy. Data supporting Figure 3A.

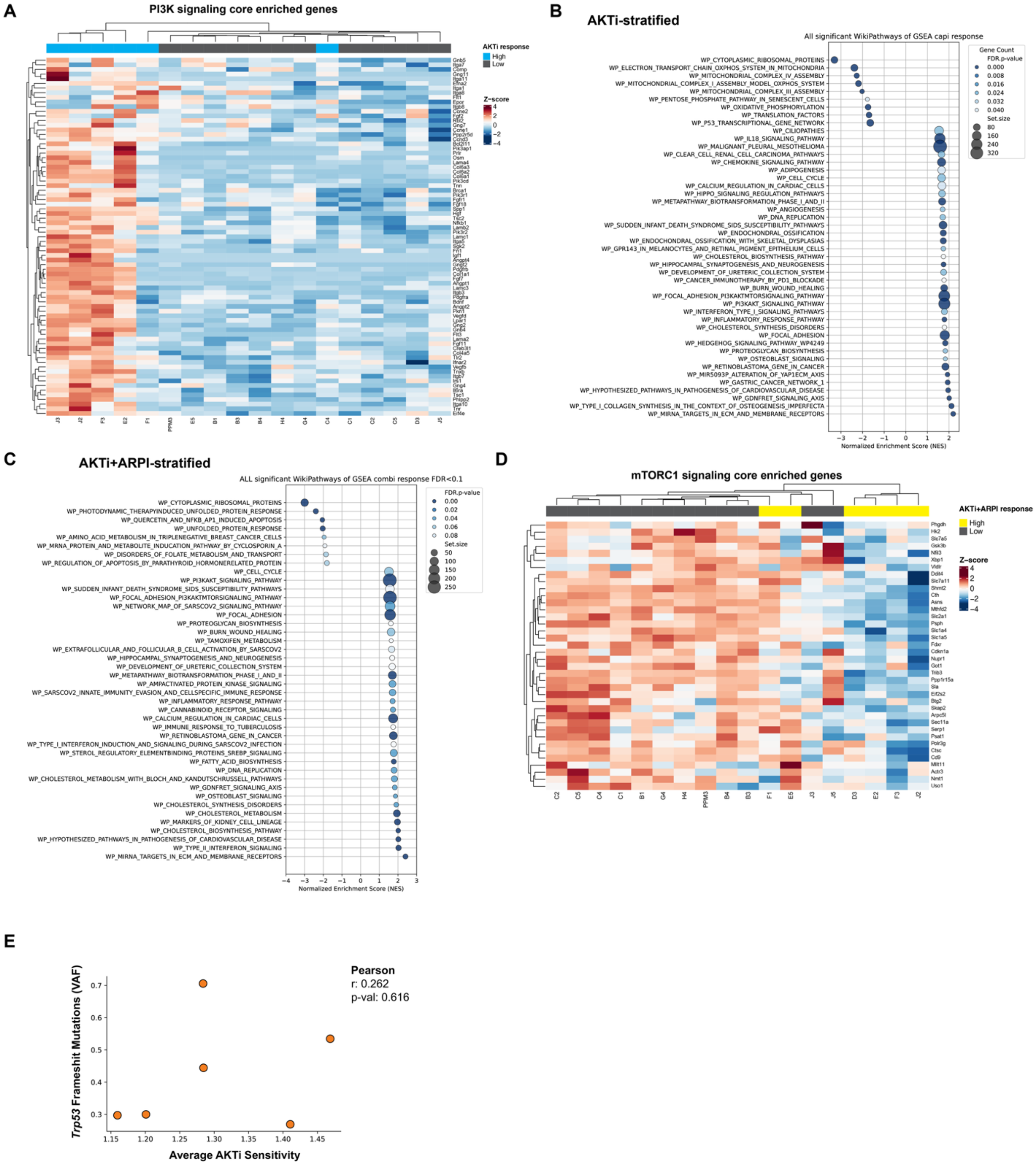


**Figure S6: Transcriptional profiling of SELs, stratified by drug response. A.** Heatmap showing normalized expression (Z-scores) of core PI3K–AKT signaling genes enriched by gene set enrichment analysis (GSEA) across all SELs (columns). Columns are annotated according to AKT inhibitor (AKTi) response status, as determined by growth assays in Figure 3A. **B-C.** GSEA pathway analysis performed on two groups of SELs ($n = 5$) stratified by AKTi response (**B**) and

AKTi+ARPI response (**C**). All WikiPathways with an FDR below 0.1 are visualized. **D.** Heatmap showing normalized expression (Z-scores) of core mTORC1 signaling genes enriched by GSEA across all SELs (columns). Columns are annotated according to AKTi+ARPI response status, as determined by growth assays in Figure 3A. **E.** Pearson correlation analysis of the variant allele frequency of all *Trp53* frameshift mutations (y-axis) and the average AKTi sensitivity (x-axis). SELs that had no identified frameshift mutations were excluded from this analysis. Data supporting analysis in Figure 3H.

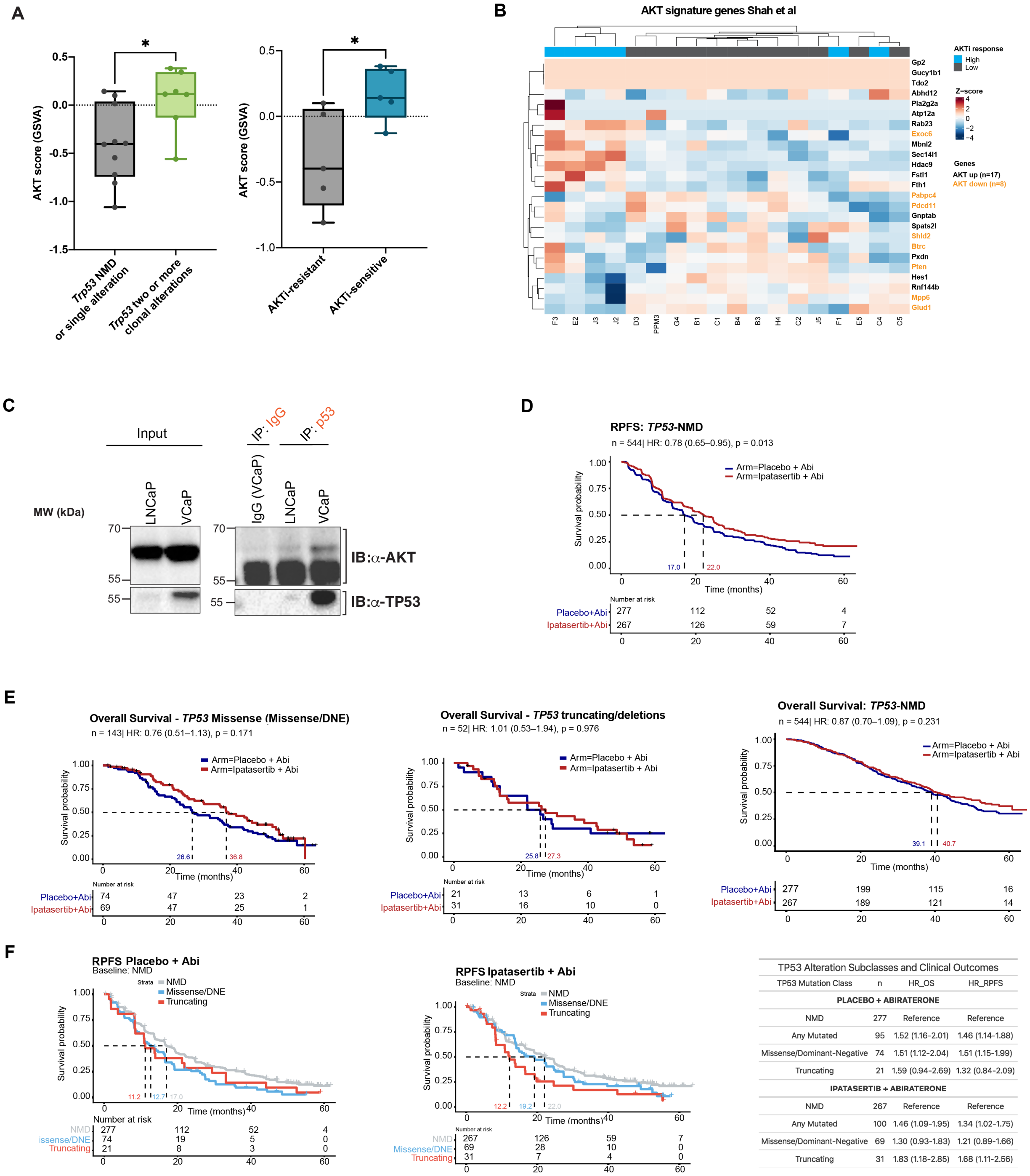


TP53 Alteration Subclasses and Clinical Outcomes

| TP53 Mutation Class | n | HR_OS | HR_RPFS |
| --- | --- | --- | --- |
| **PLACEBO + ABIRATERONE** | | | |
| NMD | 277 | Reference | Reference |
| Any Mutated | 95 | 1.52 (1.16-2.01) | 1.46 (1.14-1.88) |
| Missense/Dominant-Negative | 74 | 1.51 (1.12-2.04) | 1.51 (1.15-1.99) |
| Truncating | 21 | 1.59 (0.94-2.69) | 1.32 (0.84-2.09) |
| **IPATASERTIB + ABIRATERONE** | | | |
| NMD | 267 | Reference | Reference |
| Any Mutated | 100 | 1.46 (1.09-1.95) | 1.34 (1.02-1.75) |
| Missense/Dominant-Negative | 69 | 1.30 (0.93-1.83) | 1.21 (0.89-1.66) |
| Truncating | 31 | 1.83 (1.18-2.85) | 1.68 (1.11-2.56) |

**Figure S7: Molecular and clinical correlates of TP53 mutation status. A.** Relative AKT activity in SELs stratified by *Trp53* clonal (variant allele frequency > 0.20) mutations, including *Trp53* NMD (no mutation detected), (Table S4) or AKTi response ($n = 5$). Pathway activity scores were calculated as the difference between the GSVA scores of the up-regulated and down-regulated gene signatures ($GSVA_{up}$ - $GSVA_{down}$). Statistical significance was assessed by an unpaired t-test. **B.** Heatmap showing normalized expression (Z-scores) of core AKT signature genes across all SELs (columns). Columns are annotated according to AKTi response status, as determined by growth assays in Figure 3A. **C.** Mutant TP53 associates with AKT in human prostate cancer cells. Endogenous TP53 was immunoprecipitated from VCaP ($TP53^{pR248W},PTEN^{wt}$) and LNCaP ($TP53^{wt},PTEN^{null}$) cell lysates, and immunoprecipitates were analyzed by immunoblotting for AKT. Input and immunoprecipitated fractions are shown**.** **D.** Kaplan–Meier analysis of radiographic progression-free survival (RPFS) in participants from the IPATential150 trial treated with abiraterone plus placebo (Placebo+Abi) or abiraterone plus ipatasertib (Ipatasertib+Abi). Stratified Kaplan–Meier curves for *TP53* NMD states are shown. Hazard ratios (HRs) and 95% confidence intervals were estimated using Cox proportional hazards regression with treatment arm as the primary covariate (data supporting Figure 4D). **E.** Kaplan–Meier analysis of overall survival in participants from the IPATential150 trial treated with abiraterone plus placebo or abiraterone plus ipatasertib. Stratified Kaplan–Meier curves for *TP53* mutation states are shown. HRs and 95% confidence intervals were estimated by Cox regression analysis. **F.** Kaplan–Meier estimates of RPFS in the IPATential150 cohort stratified by *TP53* status. Hazard ratios were calculated using Cox regression analysis.
